# A genomic reference for the human gut virome reveals viral signatures with broad disease associations

**DOI:** 10.64898/2026.12.23.776574

**Authors:** Han-June Kim, Wonjong Kim, Junyeong Ma, Jun Hyung Cha, Yerin Kim, Hae Been Lee, Yurim Jung, Jungyeon Kim, Sebin Lim, Sehun Ahn, Insuk Lee

**Affiliations:** Department of Biotechnology, College of Life Science and Biotechnology, Yonsei University, Seoul 03722, Republic of Korea; DECODE BIOME Co., Ltd. Incheon 21983, Republic of Korea

## Abstract

Incomplete reference catalogs have hindered ecological interpretation of gut virome dysbiosis. Here, we present the Human Reference Gut Virome (HRGV), comprising 857,289 genomes representing 251,038 viral operational taxonomic units (vOTUs) from 29,798 samples across 49 countries, expanding cataloged vOTU diversity 2.55-fold. Structure-aware analysis increased protein functional annotations 2.95-fold, and genomic evidence linked 90.6% of viral genomes to prokaryotic hosts. Across 63 cohorts, virome diversity captured disease associations beyond those detected by bacteriome diversity, and viral profiles generally outperformed and complemented bacterial profiles in disease prediction. Virome dysbiosis reflected asymmetric shifts in existing communities, primarily involving enrichment of disease-associated, potential pathogen-linked specialist-like phages over health-associated, commensal-linked generalists, accompanied by greater genomic integration and tighter coupling with host abundance. Population-scale analysis revealed viral enterotypes with greater cross-cohort consistency in disease associations than bacterial enterotypes. HRGV provides a foundational resource for decoding gut viral ecology and its relevance to human disease.

## Introduction

The gut microbiome is a key modulator of human health, with bacteriophages increasingly recognized for their roles in microbial ecology and associations with disease^1^. Although integrative gut virome analyses have identified shared disease-associated viral signatures^2^, incomplete reference coverage, methodological heterogeneity, and uneven population and disease representation hinder cross-cohort comparisons and independent validation^3,4^. Recently, the Unified Human Gastrointestinal Virome (UHGV)^5^ consolidated existing catalogs, but its coverage remains constrained by the viral diversity represented in those collections. Limited functional annotation and host assignment further constrain the biological interpretation of disease-associated viral signatures. Moreover, how these signatures relate to broader viral community organization remains poorly understood. A comprehensive genomic reference coupled with standardized cross-cohort analyses is therefore needed to characterize gut viral diversity, community organization, and disease associations.

Here, we present the Human Reference Gut Virome (HRGV), a comprehensive genomic reference comprising 857,289 viral genomes representing 251,038 viral operational taxonomic units (vOTUs) from 29,798 samples across 49 countries. HRGV expands vOTU diversity 2.55-fold over the largest existing catalog and enhances viral genome recovery, functional annotation, and host characterization. Population-scale cross-cohort disease analyses demonstrated the superior overall and complementary predictive value of viral profiles relative to bacterial profiles and revealed ecological characteristics of recurrent disease-associated viral features. We further identified two viral enterotypes exhibiting more consistent directions of disease association across cohorts than bacterial enterotypes.

## Results

### Construction and overview of HRGV

To construct HRGV under consistent quality standards, we developed an integrated workflow for viral genome recovery from de novo assemblies with reassessment of existing catalogs (**Fig. 1a**; **Supplementary Fig. 1a**). We assembled contigs from 15,033 whole-metagenome sequencing samples across 98 studies spanning 40 countries on six continents, primarily using metaSPAdes^6^, with MEGAHIT^7^ as an alternative (**Supplementary Table 1**; **Methods**). Viral contig prediction (DeepVirFinder^8^, VIBRANT^9^, and Phigaro^10^), within-sample dereplication, and removal of bacterial sequences and non-viral mobile genetic elements were followed by validation (geNomad^11^ and VirRep^12^) and quality assessment, yielding 228,851 high-confidence contig-level viral metagenome-assembled genomes (vMAGs) from 3.58 million putative viral contigs. These included 15,822 complete (100% completeness with inverted terminal repeat, ITR or direct terminal repeat, DTR) and 27,612 high-quality genomes (≥90% completeness) provisionally classified as lytic, and 6,482 complete, 68,165 high-quality, and 110,770 medium-quality genomes (50% ≤ completeness < 90%) provisionally classified as lysogenic.

**Fig. 1.**
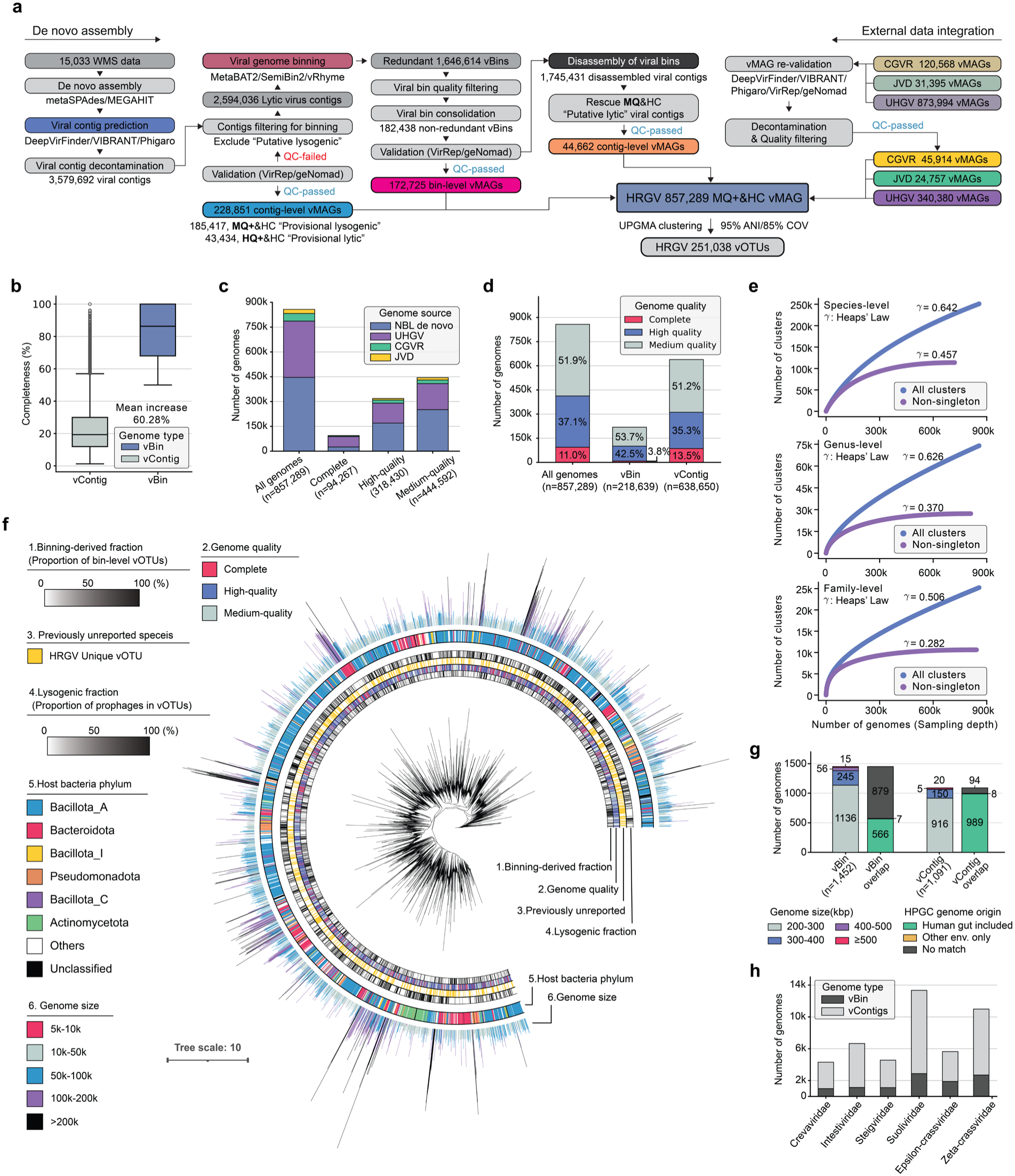
Construction and overview of the Human Reference Gut Virome. **a,** Human Reference Gut Virome (HRGV) construction pipeline. **b,** Estimated completeness of 172,725 bin-level genomes and their 848,605 constituent contigs. Boxes show medians and IQRs; whiskers extend to observations within 1.5×IQR. **c,d,** Sources of HRGV genomes by quality tier **(c)** and quality distributions by assembly type **(d)**. **e,** Rarefaction curves for species-, genus- and family-level clusters; lower fitted exponents indicate greater sampling saturation. **f,** TerL-based phylogeny of 210,466 Caudoviricetes vOTUs, annotated by binning-derived fraction, genome quality, catalog specificity, lysogenic fraction, host phylum and genome size. **g,** Huge phages (≥200 kb) by assembly type and genome size, with overlap against the Huge Phage Genome Collection (HPGC). **h,** Genomes assigned to crAss-like viral families by assembly type.

Many viral contigs did not individually meet the length or completeness requirements for inclusion as vMAGs. To recover fragmented viral genomes, we binned 2.59 million eligible, provisionally lytic contigs using MetaBAT2^13^, SemiBin2^14^, and vRhyme^15^, excluding predicted prophages to reduce host integration ambiguity. Quality filtering and within-sample consolidation of overlapping bins yielded 172,725 bin-level vMAGs, rescuing 848,605 otherwise excluded contigs and increasing mean estimated completeness by 60.3% (**Fig. 1b**). Reassessment of 1,745,431 contigs from 1,259,327 bins failing quality filtering or viral validation recovered an additional 44,662 medium-quality contig-level vMAGs, bringing the total number of de novo vMAGs to 446,238.

To extend coverage beyond these assemblies, we incorporated genomes from the Unified Human Gastrointestinal Virome (UHGV)^5^, which integrates 12 existing catalogs, together with the Japanese Virome Database (JVD)^16^ and Chinese Gut Viral Reference (CGVR)^17^, neither of which was included in UHGV. We reassessed 873,994 UHGV, 31,395 JVD, and 120,568 CGVR genomes using the viral identification, decontamination, and contig-level quality criteria established for HRGV. This standardized reassessment retained 340,380 (38.9%), 24,757 (78.9%), and 45,914 (38.1%) genomes, respectively (**Supplementary Table 2**). The low retention rates for UHGV and CGVR, both below 40%, highlight the stringency of HRGV quality and viral validation criteria.

The resulting HRGV comprises 857,289 vMAGs (411,051 externally sourced and 446,238 de novo assembled), of which 94,267 (11.0%) are complete, 318,430 (37.1%) high-quality, and 444,592

(51.9%) medium-quality (**Fig. 1c**; **Supplementary Table 3**). Complete and high-quality genomes (HQ+) constituted 48.1% of HRGV, with de novo assemblies, UHGV, CGVR, and JVD contributing 22.8%, 21.4%, 2.8%, and 1.2% of the full catalog, respectively. Including originally binned CGVR genomes, HRGV contains 218,639 bin-level (25.5%) and 638,650 contig-level (74.5%) vMAGs (**Fig. 1d**). Bins contained more high-quality (42.5% versus 35.3%) but fewer complete genomes (3.7% versus 13.5%), potentially because unresolved contig order obscures terminal-repeat signatures. Comparable HQ+ proportions in bins and contigs (46.2% versus 48.8%) indicate that binning expanded genome recovery without substantially compromising estimated completeness.

Clustering vMAGs at 95% average nucleotide identity (ANI) and 85% coverage (COV) yielded 251,038 species-level viral operational taxonomic units (vOTUs). Clustering based on average amino acid identity (AAI) and gene-sharing thresholds calibrated against International Committee on Taxonomy of Viruses (ICTV) reference genomes^18^ yielded 74,006 genus-level (vGEN) and 25,243 family-level (vFAM) clusters (**Supplementary Tables 4–5**; **Methods**). Taxonomic assignments integrating ICTV references and compatible UHGV classifications were consolidated using a 70% within-vOTU consensus (**Supplementary Table 6**; **Methods**). Most vOTUs were classified only to the class (195,972; 78.1%) or family (38,515; 15.3%) level, highlighting their limited representation in established lower-rank taxa. Rarefaction analysis revealed continued diversity accumulation across species, genera, and families, with Heaps’ law exponents of 0.642, 0.626, and 0.506, respectively (**Fig. 1e**; **Supplementary Table 7**). Excluding singletons reduced these exponents to 0.457, 0.370, and 0.282, respectively, indicating that infrequently recovered lineages substantially contributed to continued diversity expansion. Host integration and lysogeny-associated genomic features classified 444,139 genomes (51.8%) as putatively lysogenic and 413,150 (48.2%) as putatively lytic (**Supplementary Table 8**; **Methods**).

Given the predominance of Caudoviricetes in HRGV (97.8% of genomes) and limited conservation of the large terminase subunit (TerL) across viral classes, we restricted TerL-based phylogenetic analysis to 210,466 Caudoviricetes vOTUs. The resulting phylogeny revealed predominant Bacillota_A host associations, with Bacteroidota and Actinomycetota associations concentrated in specific clades (**Fig. 1f**; **Methods**). Most HRGV genomes were 10–100 kbp, with huge phages (≥200 kbp) distributed across multiple lineages. Binning recovered 57.3% of jumbo phages (200–500 kbp; 1,437 of 2,508) and 42.9% of megaphages (≥500 kbp; 15 of 35), increasing huge phage recovery by 133.1% over contig-level recovery alone (**Fig. 1g**). Of the bin-derived huge phage genomes, 39.5% matched the Huge Phage Genome Collection (HPGC)^19^, comprising 7,230 genomes from diverse environments. Binning also expanded recovery across all six crAss-like lineages, contributing 10,669 (23.5%) of 45,483 crAss-like vMAGs and increasing recovery by 30.6% (**Fig. 1h**).

### Expanded genomic and geographic coverage of HRGV improves gut virome profiling

Geographic representation is critical for capturing human gut viral diversity, as virome composition varies across populations with distinct dietary, environmental, and lifestyle factors. By integrating existing catalogs with de novo assembled viral genomes, HRGV expanded metagenomic sample coverage by 1.57-fold relative to UHGV, the largest existing catalog (29,798 versus 19,008 samples; **Fig. 2a**; **Supplementary Fig. 2a**). Of the HRGV samples, 27,267 (91.5%) had an identified country of origin, extending geographic coverage from 44 countries and territories in UHGV to 49 in HRGV across six continents (**Supplementary Table 9**). HRGV incorporated 891 samples from five previously unrepresented countries (South Korea, Congo, South Africa, Thailand, and Chile), while substantially expanding sampling in China, Japan, Malaysia, Tanzania, and Cameroon. The largest proportional increases occurred in Asia (2.41-fold) and Africa (2.02-fold), improving the representation of historically under-sampled populations (**Supplementary Fig. 2b,c**).

**Fig. 2.**
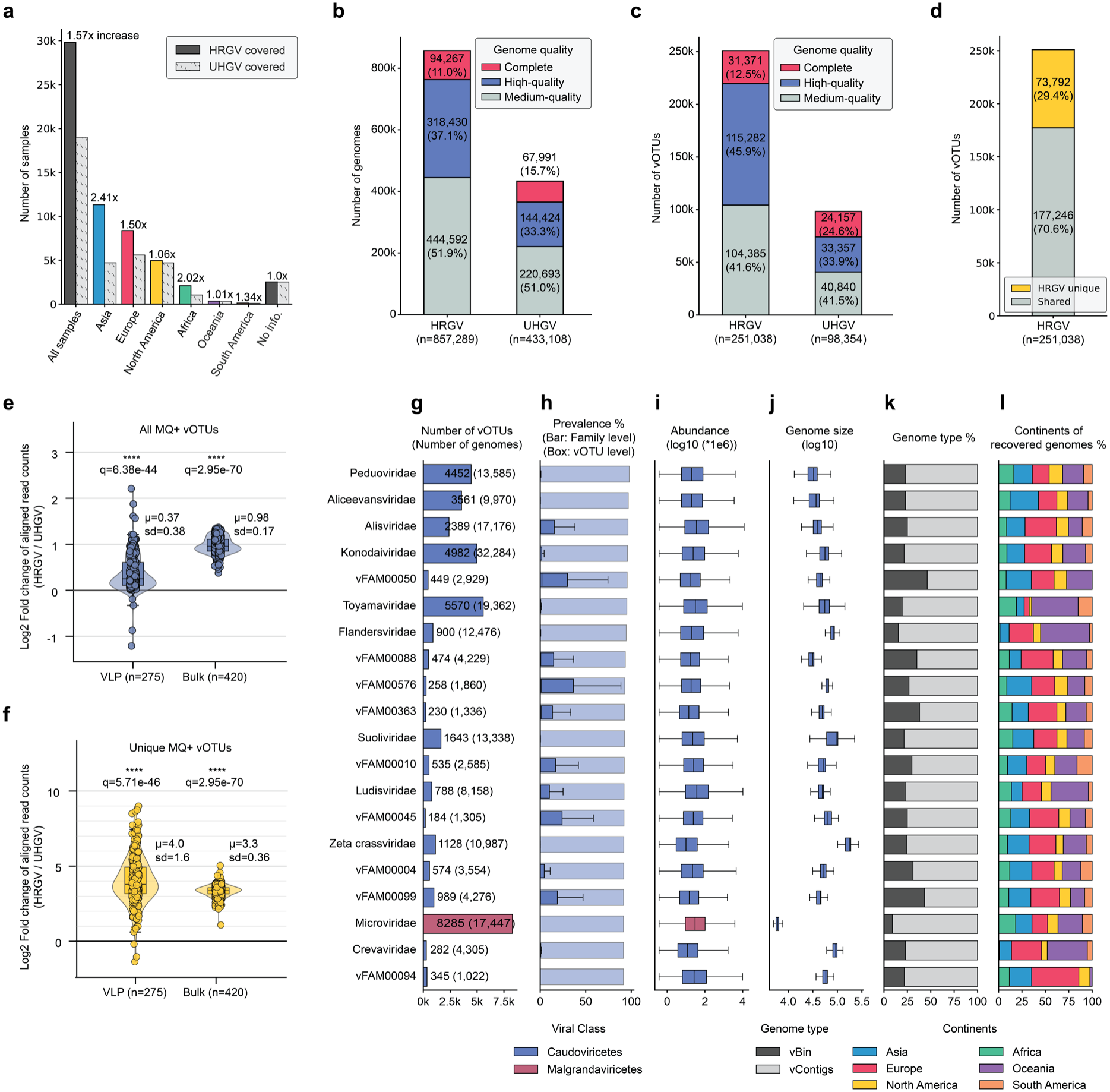
Reference coverage and taxonomic composition of the human gut virome. **a,** Geographic sample coverage of HRGV and UHGV. **b,c,** Numbers and quality distributions of genomes **(b)** and species-level vOTU representatives **(c). d,** HRGV-specific vOTUs lacking matches in external references. **e,f,** Read recruitment by HRGV relative to UHGV using all **(e)** or catalog-specific **(f)** MQ+ vOTUs. Points represent samples; μ and SD summarize log_2_ fold changes. **g–l,** Characteristics of the 20 most prevalent viral family-level groups, including vOTU counts with genome counts in parentheses **(g),** family prevalence (bars) and constituent-vOTU prevalence (boxes; **h**), log_10_(1e6*abundance) **(i)**, genome length **(j)**, assembly type **(k)** and normalized continental origin **(l).** Boxes show medians and IQRs; whiskers extend to observations within 1.5×IQR. (**e,f,** two-sided paired Wilcoxon signed-rank tests with BH correction. **** *q* < 0.0001.)

We next compared viral genome and species-level vOTU counts and quality distributions between HRGV and UHGV. HRGV contained 857,289 medium-quality or higher (MQ+) vMAGs, a 1.98-fold increase over UHGV MQ+ (433,108), with 1.39-, 2.20-, and 2.01-fold increases in complete, high-quality, and medium-quality genomes, respectively (**Fig. 2b**). Species-level diversity increased 2.55-fold, from 98,354 to 251,038 vOTUs (**Fig. 2c**). Based on representative genome quality, high-quality vOTUs showed the largest increase (3.46-fold; from 33,357 to 115,282), followed by medium-quality (2.56-fold) and complete (1.30-fold) vOTUs.

To assess diversity absent from existing catalogs, we examined 123,572 species-level vOTUs composed exclusively of de novo assembled genomes. Species-level correspondence was assessed against 696,299 reference genomes from cnGVC, ICTV, UHGV, JVD, and CGVR using ≥95% ANI and ≥85% COV (**Methods**). A vOTU was designated as HRGV-specific only if none of its member genomes matched any reference under these criteria. We identified 73,792 HRGV-unique vOTUs, accounting for 29.4% of the species-level diversity in HRGV (**Fig. 2d**; **Supplementary Table 10**). Together, these advances establish HRGV as a comprehensive genomic resource with broader geographic coverage, substantially expanded viral diversity, and improved genome quality.

A key objective of expanding viral reference catalogs is to improve viral detection and taxonomic profiling. We assessed read recruitment using 695 samples from six independent cohorts excluded from both catalog construction datasets: three VLP-enriched (275 samples) and three bulk metagenomic cohorts (420 samples), each sequencing strategy comprising two adult and one pediatric cohort with healthy and diseased individuals **(Supplementary Table 11**; **Methods**). Using full reference sets, HRGV (251,038 vOTUs) achieved 1.29- and 1.97-fold higher recruitment than UHGV (98,354 vOTUs) in VLP and bulk samples, respectively (**Fig. 2e**). These differences increased to 16.45- and 10.13-fold using catalog-specific references (73,792 HRGV-specific versus 12,995 UHGV-specific vOTUs; **Fig. 2f**; **Methods**). Higher recruitment with HRGV was consistent across age and health-status groups, ranging from 1.21- to 2.26-fold for full references and from 9.69- to 18.82-fold for catalog-specific references (**Supplementary Fig. 3a–d**). These results demonstrate the utility of expanded reference coverage in HRGV for more comprehensive virome profiling across sequencing strategies, age groups, and health conditions.

### Taxonomic, ecological and genomic landscape of the human gut virome

Previous catalog-based studies have characterized human gut virome diversity^16,20,21^, but differences in reference coverage and taxonomic frameworks complicate cross-study comparisons. Recent taxonomic revisions replacing morphology-based families with classifications reflecting genomic relationships further motivate reassessment^22^. Leveraging the expanded genomic coverage and harmonized taxonomy of HRGV, we characterized the taxonomic diversity, ecological distribution, and genomic properties of the human gut virome by profiling 31,408 metagenomic samples from 49 countries across six continents (**Fig. 2g–l**; **Supplementary Table 12**).

The 20 most prevalent family-level groups were detected in 91.5–97.9% of samples, led by Peduoviridae (97.9%) (**Fig. 2g,h**). Nineteen belonged to Caudoviricetes, and nine retained provisional HRGV_vFAM identifiers, highlighting unresolved taxonomy among prevalent gut viruses. Named families included previously characterized gut viral groups, Toyamaviridae and Konodaiviridae^23^, and Alisviridae and Ludisviridae, identified through studies of *Porphyromonas gingivalis* prophages and related oral and intestinal sequences^24^. Despite widespread family-level occurrence, median vOTU prevalence was below 1% in 17 groups and only 0.076% in Peduoviridae, indicating that high family-level prevalence reflects the occurrence of different constituent viruses across individuals. Relative-abundance distributions of detected vOTUs overlapped across groups, distinguishing prevalence from abundance when present (**Fig. 2h,i**).

The 20 groups encompassed 184–8,285 vOTUs each, with Microviridae exhibiting the greatest species-level diversity and the smallest median genome length (6.0 kbp), compared with 31.6‒ 175.1 kbp in other groups (**Fig. 2g,j**). Viral binning contributed an average of 33.0% of recovered genomes in provisional families, reaching 46.3% in HRGV_vFAM00050 and 43.5% in HRGV_vFAM00099, compared with 20.8% across named families, highlighting its contribution to expanding taxonomically unresolved lineages (**Fig. 2k**).

Eighteen groups included genomes recovered from all six continents, whereas HRGV_vFAM00050 and HRGV_vFAM00094 lacked genomes recovered from South America. After normalization by continental sample counts, no continent accounted for ≥40% of genome recovery in 15 groups. Notable regional concentrations included Oceania for Toyamaviridae (49.7%), Flandersviridae (52.2%), and Crevaviridae (42.7%), and Europe for HRGV_vFAM00094 (50.4%) (**Fig. 2l**). Collectively, these analyses reveal substantial species-level and genomic diversity within geographically widespread viral families and highlight the contribution of viral binning to characterizing prevalent yet taxonomically unresolved lineages.

### Functional diversity and auxiliary gene repertoires of the human gut virome

To characterize the functional diversity of HRGV, we predicted 54,235,010 protein-coding sequences from 857,289 viral genomes (**Fig. 3a**; **Methods**). Incorporating Phold^25^, which combines ProstT5^26^-derived structural representations with Foldseek^27^ searches, increased functional annotation coverage from 18.3% (9,916,049 proteins) with sequence-based Pharokka^28^ to 53.9% (29,212,678 proteins), a 2.95-fold increase. Functional assignments increased 2.24–4.72-fold across all nine Prokaryotic virus Remote Homologous Groups (PHROG)^29^ categories (**Fig. 3b**).

**Fig. 3.**
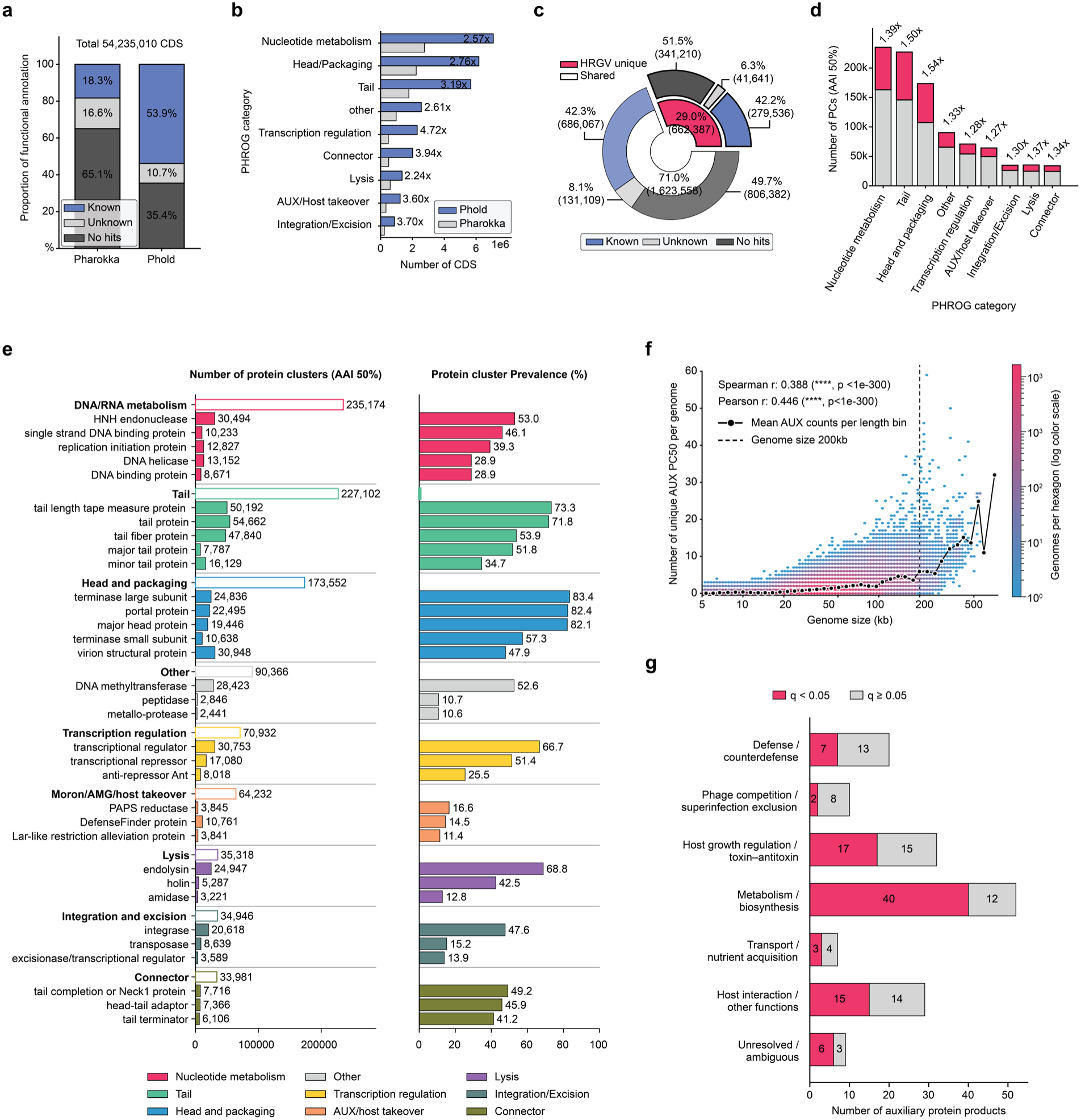
Functional diversity and auxiliary repertoires of the human gut virome. **a,b** Annotation coverage of 54,235,010 HRGV proteins using sequence-based Pharokka and structure-informed Phold **(a)** and annotated protein counts across nine PHROG categories **(b). c,d,** HRGV-specific and shared protein clusters at 50% amino acid identity (PC50) and their annotation coverage **(c)**, with cluster counts by PHROG category **(d). e,** PC50 counts and prevalence of selected protein products across vOTUs. Outlined bars show category totals, with the 3–5 most prevalent products displayed separately. **f,** Genome length and distinct auxiliary PC50 counts across all HRGV genomes. Colors indicate genome density, and black points show mean counts within genome-length bins. Correlations were calculated for 833,442 genomes ≥10 kbp, including genomes without auxiliary clusters. **g,** Numbers of auxiliary protein products differing significantly in prevalence between huge phages (≥200 kbp) and smaller phages (≥10 and <200 kbp). (**f,** two-sided Spearman and Pearson correlations. **** *P* < 0.0001. **g,** two-sided Fisher’s exact tests with BH correction across 159 products.)

To assess expansion of the viral protein repertoire, we applied the same hierarchical clustering procedure to 67,528,484 proteins from ICTV, UHGV, cnGVC, JVD, and CGVR and jointly clustered their PC50 representatives with those from HRGV at ≥50% amino acid sequence identity and ≥80% alignment coverage (**Methods**). We identified 662,387 HRGV-unique PC50 clusters (29.0%), derived exclusively from de novo assembled genomes (**Fig. 3c**). Functional annotation coverage was comparable between HRGV-unique and shared clusters (42.2% versus 42.3%). Beyond virion structural proteins, HRGV-unique clusters expanded the representation of nucleotide metabolism (66,118), transcription regulation (15,587), auxiliary metabolism and host takeover (13,456), and integration and excision (8,009) by 1.27–1.39-fold relative to shared clusters alone (**Fig. 3d**). Together, structure-informed annotation and de novo genome recovery substantially expanded the characterized functional repertoire of human gut viruses.

We next characterized the functional landscape of the human gut virome by examining PC50 diversity across functional categories and the prevalence of major protein products across vOTUs (**Fig. 3e**). Nucleotide metabolism, tail proteins, and head formation and packaging comprised the largest repertoires. Terminase large subunits, portal proteins, and major head proteins occurred in 82.1–83.4% of vOTUs, while single-stranded DNA-binding proteins, replication initiation proteins, and DNA helicases occurred in 28.9–46.1%, reflecting their central roles in viral replication and propagation^30,31^. Transcriptional regulators (66.7%), repressors (51.4%), and integrases (47.6%) highlighted widespread capacities for gene regulation, genome integration, and lysogenic–lytic transitions^32^, while endolysins (68.8%) and holins (42.5%) represented complementary host-cell lysis machinery^33^. Despite comprising the smallest repertoire, connector proteins were broadly distributed, with major products occurring in 41.2–49.2% of vOTUs.

Alongside core viral functions, auxiliary genes can redirect host metabolism and cellular resources and overcome barriers to infection^34^. In HRGV, auxiliary metabolism and host takeover comprised 64,232 PC50 clusters, comparable to transcription regulation (70,932), but their leading products, including PAPS reductase, DefenseFinder-associated proteins, and Lar-like restriction-alleviation proteins, were less prevalent (11.4–16.6% versus 51.4–66.7%; **Fig. 3e**). This contrast suggests a diverse auxiliary repertoire distributed among more restricted subsets of viruses.

Given the extensive auxiliary repertoires previously reported in large phages^35^, we examined the relationship between genome size and the number of distinct auxiliary PC50 clusters across 833,442 genomes ≥10 kbp. Auxiliary cluster counts increased with genome size (Pearson’s r = 0.446, P < 10⁻³⁰⁰; **Fig. 3f**). Huge phages (≥200 kbp; n = 2,543) encoded 5.54-fold more auxiliary clusters than smaller phages (mean 7.57 versus 1.37), with at least one cluster detected in 98.8% and 63.8% of genomes, respectively. Thus, auxiliary gene carriage was nearly universal among huge phages.

Of 159 auxiliary protein products tested, 86 were significantly enriched and four depleted in huge phages relative to genomes of 10–200 kbp (q < 0.05; **Fig. 3g**; **Supplementary Fig. 4**; **Supplementary Table 13**). Enrichment was most extensive in metabolism and biosynthesis (39 of 52 products), including NAD⁺ biosynthesis^36^ and cobalamin biosynthesis, precursor uptake, and nucleotide production. Enriched products also included those associated with host growth regulation and toxin–antitoxin functions (16 of 32)^37,38^, host interaction and other functions (14 of 29), and defense and counterdefense (7 of 20), including anti-CRISPR^39^, antirestriction, and restriction-alleviation. By contrast, only two of ten products associated with phage competition and superinfection exclusion were enriched^40^. Together, these findings identify huge gut phages as reservoirs of auxiliary functions involved in metabolism, host regulation, and counterdefense, consistent with an evolutionary trade-off between genome economy and greater control over host processes^41^.

### Lineage-dependent virus–host connectivity and genomic correlates of broad inferred host ranges

To characterize virus–host connectivity in the human gut, we combined CRISPR spacer matches and near-identical virus–host genome alignments supporting integration (**Methods**). Comparisons against 155,211 bacterial and archaeal genomes from the Human Reference Gut Microbiome (HRGM2)^42^ linked 776,884 HRGV genomes (90.6%), representing 229,650 species-level vOTUs (91.5%), to at least one host. Of these genomes, 71.1% were supported by CRISPR alone, 5.2% by integration alone, and 23.7% by both. Host connectivity was dominated by Bacillota_A and Bacteroidota, consistent with the predominance of Clostridia- and Bacteroidia-linked phages in previous human gut virome catalogs^20^, and extended to archaeal lineages, including Methanobacteriota and Thermoplasmatota (**Fig. 4a,b**).

**Fig. 4.**
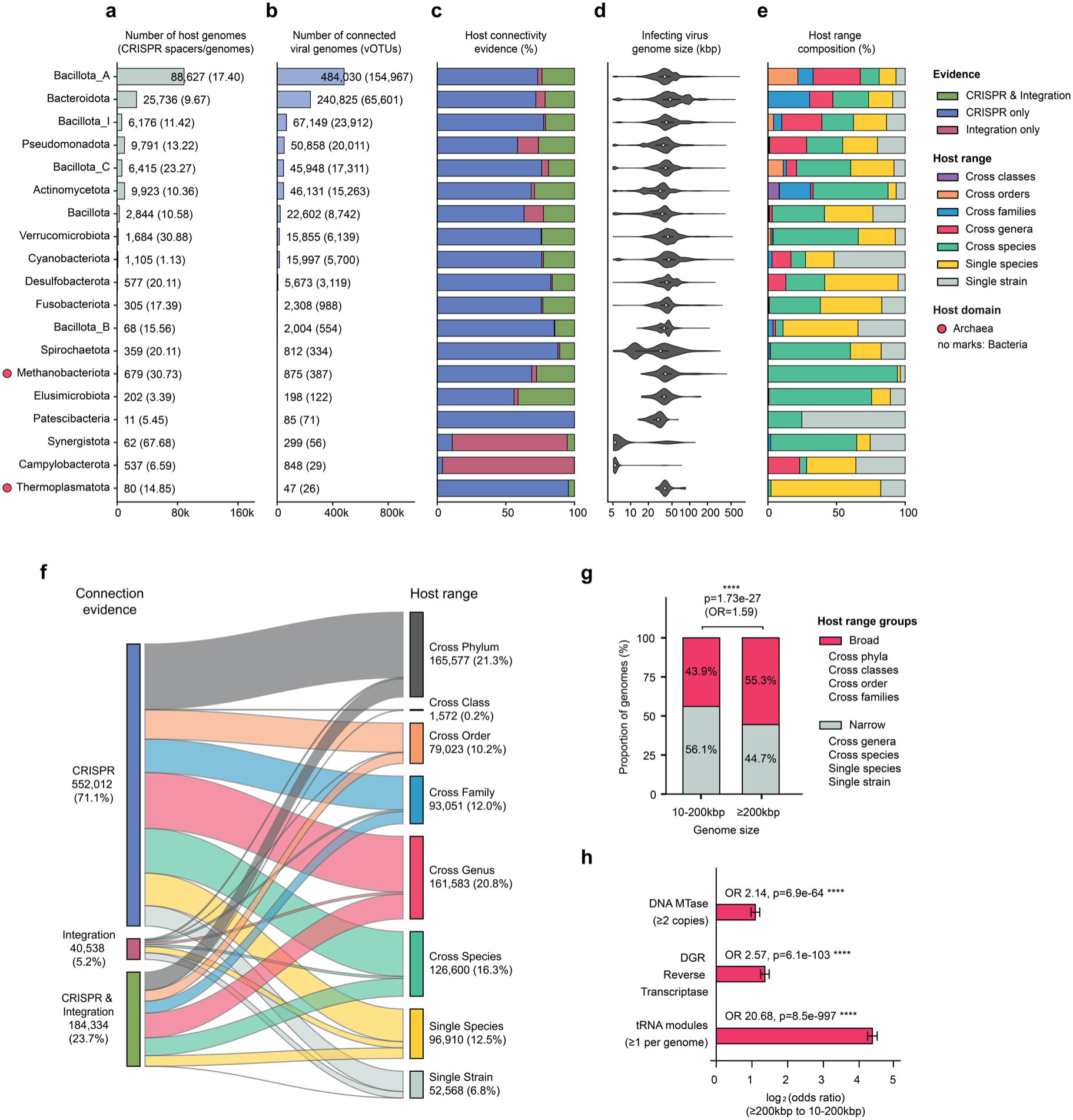
Host connectivity and genome-size-associated variation in the human gut virome. **a–e,** Virus–host linkage by host phylum: host genome numbers and mean CRISPR spacer counts per genome **(a),** linked viral genome counts with vOTU counts in parentheses **(b),** linkage evidence **(c),** viral genome sizes **(d)** and inferred host-range composition within each phylum **(e). f,** Linkage evidence and inferred host ranges of 776,884 host-linked viral genomes. **g,h,** Huge (≥200 kbp) versus non-huge (≥10 and <200 kbp) phages, comparing inferred host ranges spanning multiple families or higher ranks **(g)** and host-interaction-associated features **(h).** tRNA modules comprise ≥2 consecutive tRNAs separated by ≤500 bp. (**g,h,** two-sided Fisher’s exact tests with unadjusted *P* values. Error bars in **h** indicate 95% confidence intervals. **** *P* < 0.0001.)

The relative contributions of CRISPR and integration evidence varied across host phyla, consistent with lineage-dependent CRISPR–Cas distributions^43^ (**Fig. 4c**). Although CRISPR-only evidence predominated in 17 of 19 host groups, integration supported 28.9% of all host-linked genomes. Integration-only evidence dominated in Campylobacterota (95.4%) and Synergistota (79.6%), consistent with previous reports of prophages in these lineages^44,45^. Despite the highest average spacer content (67.7 per host genome), Synergistota had relatively few CRISPR-supported associations, highlighting the complementary value of integration evidence. Viral genome lengths ranged from 5.0 to 710.2 kbp, with phylum-specific medians of 29.3–48.8 kbp across 17 phyla, but only approximately 5.4 kbp for Campylobacterota and Synergistota (**Fig. 4d**).

Within individual host phyla, associations restricted to a single genus or narrower taxonomic ranks accounted for ≥70% of classified genomes in 15 of 19 groups. Broader associations occurred in Bacillota_A (34.4% spanning genera within a family) and Bacteroidota (30.2% spanning families within an order) (**Fig. 4e**). Across all host-linked genomes, 339,223 (43.7%) had associations spanning at least two host families, including 165,577 (21.3%) spanning phyla (**Fig. 4f**). Consistent with recent Hi-C and long-read studies^46,47^, these findings challenge a uniformly species- or strain-restricted view of phage–host relationships. These findings reveal extensive virus–host associations across taxonomic boundaries, prompting us to examine genomic features associated with broader inferred host ranges.

Larger viral genomes may support infection across diverse hosts through expanded capacities to modulate host processes^41^. Given their extensive auxiliary repertoires, we examined whether huge phages exhibited broader inferred host ranges. Among 757,054 host-linked genomes ≥10 kbp, huge phages showed significantly broader inferred host ranges (OR = 1.59, P = 1.73e-27; **Fig. 4g**) and enrichment of genomic features previously associated with broad host ranges^5^, including multiple DNA methyltransferase (MTase) copies (OR = 2.14, P = 6.86e-64) and diversity-generating retroelement (DGR)-associated reverse transcriptases (OR = 2.57, P = 6.13e-103). Phage-encoded tRNAs can sustain translation by counteracting host defenses that degrade tRNAs. tRNA modules, defined as clusters of ≥2 tRNAs separated by consecutive gaps of ≤500 bp, showed the strongest enrichment (OR = 20.68, P=8.5e-997; **Fig. 4h**), potentially supporting viral translation against host defenses^48^.

### Gut virome diversity captures complementary signatures of dysbiosis

Although alterations in bacteriome diversity are well-established signatures of gut dysbiosis, whether virome diversity captures comparable or complementary disease-associated changes remains poorly understood. Leveraging the expanded coverage of HRGV, we systematically compared three aspects of virome and bacteriome diversity, in terms of alpha diversity, uniqueness and beta diversity, using genus-level profiles of 10,454 metagenomes across 69 disease–control comparisons from 63 cohorts, each comprising ≥20 healthy and ≥20 disease samples (**Supplementary Fig. 5a; Supplementary Table 14; Methods**).

Disease-associated changes were largely concordant in direction between the virome and bacteriome for alpha diversity (Shannon, 88.4%; Simpson, 79.7%) and uniqueness, defined as dissimilarity to the nearest other sample (Kendall, 84.1%; Bray–Curtis, 71.0%; **Fig. 5a,b**, **Supplementary Fig. 5b,c**). Disease samples generally exhibited lower alpha diversity and higher uniqueness, consistent with reduced diversity and increased interindividual divergence in dysbiosis^49–52^. Despite previous reports of weakened viral–bacterial alpha-diversity coupling in dysbiosis^1^, correlations between virome and bacteriome diversity did not differ significantly between healthy and disease groups (q = 0.102–0.136; **Supplementary Fig. 5d**).

**Fig. 5.**
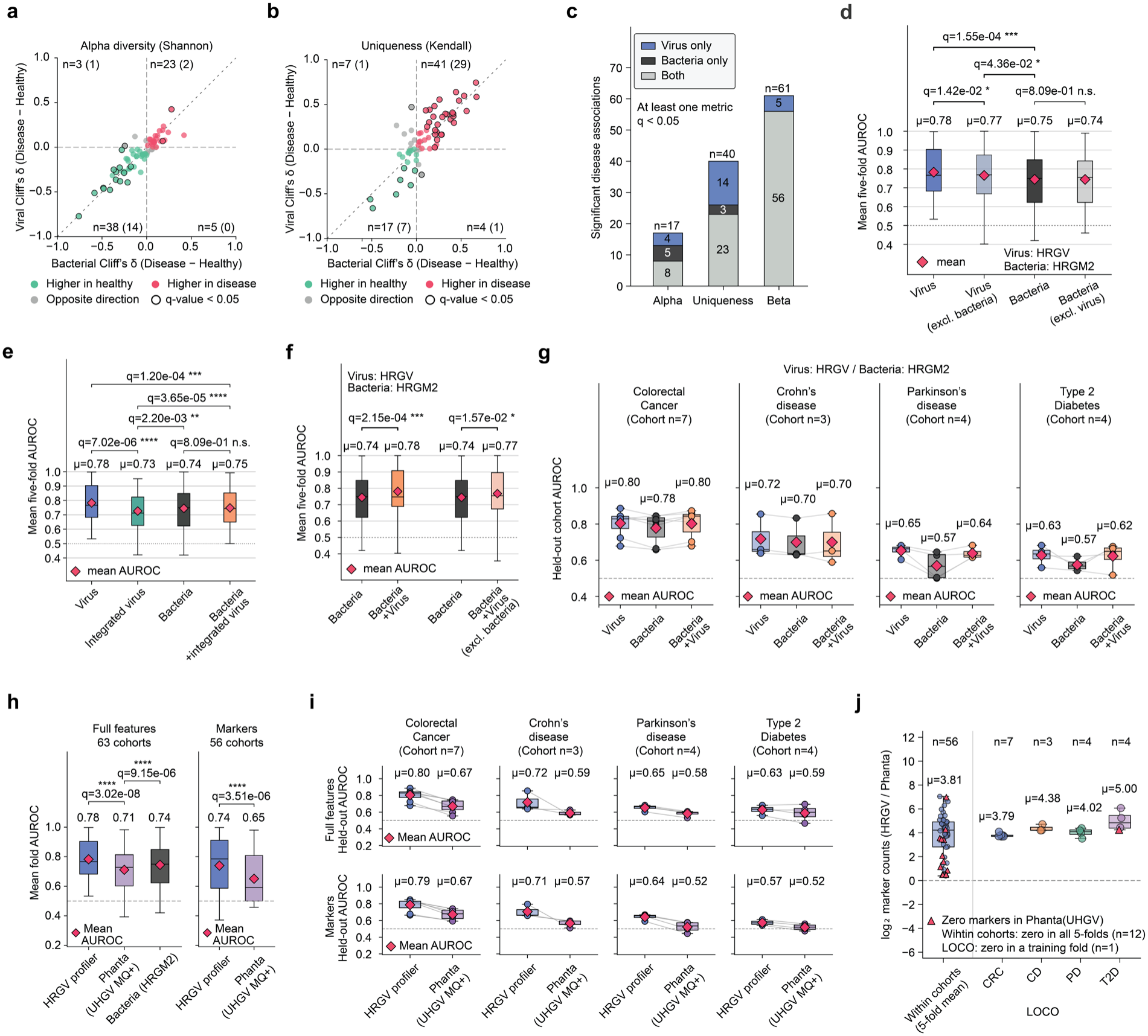
Disease-associated diversity and predictive performance of viral and bacterial profiles. **a,b** Disease-associated effect sizes (Cliff’s δ) for Shannon diversity (a) and Kendall uniqueness **(b)** across 69 disease–healthy comparisons. **c,** Shared and domain-specific significant diversity associations. **d–f,** Within-cohort prediction comparing reciprocal read exclusion **(d),** integrated viral profiles **(e)** and profile combinations **(f)** across 63 cohorts. **g,** Leave-one-cohort-out (LOCO) prediction using viral, bacterial and combined profiles. **h,i,** HRGV versus Phanta prediction using full profiles and training-selected markers within cohorts **(h)** and in LOCO **(i)**. **j,** Log₂ ratios of HRGV to Phanta marker counts, calculated with a 0.5 pseudocount; triangles indicate markers detected only by HRGV. Boxes show medians and IQRs, whiskers extend to observations within 1.5×IQR, and diamonds indicate means. (**d–f,h**, two-sided paired Wilcoxon signed-rank tests with BH correction. * *q* < 0.05, ** *q* < 0.01, *** *q* < 0.001, **** *q* < 0.0001; n.s., not significant.)

Alpha diversity detected significant disease associations in only 17 comparisons (24.6%; four virome-only, five bacteriome-only and eight shared; **Fig. 5c**), suggesting that dysbiosis often occurs without consistent shifts in richness and evenness^1^. Uniqueness detected associations in 40 comparisons (58.0%; 14 virome-only, three bacteriome-only and 23 shared), suggesting that virome uniqueness may serve as a more informative indicator of dysbiosis and disease status than bacteriome uniqueness. Beta diversity detected associations most frequently (61 comparisons, 88.4%; five virome-only and 56 shared). Viral communities also exhibited greater dispersion in disease groups (Bray–Curtis, q = 8.13e-05; Kendall, q = 3.58e-05; **Supplementary Fig. 5e,f**), extending support for the Anna Karenina principle^53^ to the human gut virome. Together, these findings highlight the complementary value of virome diversity in characterizing disease-associated alterations in the gut microbiome.

### HRGV-based virome profiles improve disease prediction and characterization

Given the broader disease associations of virome diversity, we investigated whether viral taxonomic profiles provide stronger and complementary signals for disease prediction. Using XGBoost^54^ classifiers with identical stratified fivefold cross-validation splits within each of the 63 cohorts (**Methods**), viral profiles achieved a significantly higher mean AUROC than bacterial profiles (0.783 vs. 0.745, q = 1.55e-04; **Fig. 5d**). Removing bacterial-assigned reads modestly reduced viral AUROC (Δ = −0.017, q = 0.0142), suggesting a contribution from overlapping reads, potentially including prophages. Nevertheless, viral profiles outperformed bacterial profiles (0.766 vs. 0.745, q = 0.0436), whereas removing viral-assigned reads did not significantly affect bacterial performance (q = 0.809). Integrated-virus profiles performed worse than bacterial profiles (q = 0.0022) and provided no significant improvement when combined with them (q = 0.809; **Fig. 5e**). By contrast, incorporating viral profiles significantly improved bacterial-model AUROC (Δ = 0.036, q = 2.15e-04), even after excluding bacterial-assigned reads from viral profiles (Δ = 0.023, q = 0.0157; **Fig. 5f**). Under the more stringent leave-one-cohort-out validation setting, viral and combined profiles achieved higher mean AUROCs than bacterial profiles across all four diseases examined (colorectal cancer, Crohn’s disease, Parkinson’s disease and type 2 diabetes), particularly the latter two (**Fig. 5g**), supporting the cross-cohort generalizability and complementary predictive value of virome profiles.

To assess the dependence of viral predictive performance on the reference catalog and profiling workflow, we compared HRGV- and UHGV-based profiles generated by the Kraken2-based profilers, HRGV-Profiler and Phanta, respectively, using matched samples and cross-validation splits (**Methods**). Using all taxonomic features, HRGV achieved a significantly higher mean AUROC than UHGV (0.783 vs. 0.711, q = 3.02e-08), which underperformed a bacterial (HRGM2) profile (0.745, q = 9.15e-06; **Fig. 5h**). HRGV also outperformed UHGV in prediction using disease-associated features identified by MaAsLin2^55^ within each training fold (0.740 vs. 0.651 across 56 evaluable cohorts, q = 3.51e-06). Under leave-one-cohort-out validation across the four diseases, HRGV consistently achieved higher mean AUROCs, with gains of 0.038–0.134 and 0.055–0.140 for all-feature and selected-feature prediction, respectively (**Fig. 5i**).

The superior predictive performance of HRGV was accompanied by broader recovery of disease-associated features, with approximately 14-fold more features identified within cohorts and 14–32-fold more across diseases in cross-cohort validation (**Fig. 5j**). Notably, UHGV yielded no significant features in any training fold of 12 cohorts or in one cross-cohort training set for type 2 diabetes, whereas HRGV recovered disease-associated features in all these cases. Together, these results highlight the importance of comprehensive viral profiling for capturing disease-associated signatures and improving prediction within and across cohorts.

### Cross-cohort recurrent viral features capture generalizable signatures of dysbiosis

Identifying shared signatures of dysbiosis that generalize to previously unseen diseases could broaden the applicability of microbiome-based disease screening without requiring disease-specific training cohorts. Leveraging the expanded repertoire of disease-associated viral features recovered by HRGV, we developed a recurrence-based feature selection framework using repeated study-blocked cross-validation^56^ (**Supplementary Fig. 6a**, **Methods**). We generated genus-level viral profiles for 8,876 metagenomes with age metadata from 60 studies spanning 39 diseases, 25 countries and six continents (**Supplementary Table 15**). Across 1,555 folds, each withholding four studies representing distinct countries, continents and diseases, we identified age-adjusted disease-associated genera using MaAsLin2^55^ and evaluated XGBoost classifiers in held-out studies using normalized AUROC and AUPR (**Supplementary Fig. 6b**). Prioritizing directional consistency and performance-weighted recurrence at an elbow-based cutoff (>0.87) yielded 3,979 cross-cohort recurrent features (HRDR features), comprising 3,233 health-enriched (HR) and 746 disease-enriched (DR) genera (**Supplementary Fig. 6c,d; Supplementary Table 16**).

We evaluated classifiers trained on the development set using 2,363 metagenomes from 18 independent cohorts, including 15 diseases and four countries absent from development. Despite comprising only 6.3% of all viral genera (62,798), HRDR features significantly outperformed features identified by pooled differential abundance analysis (47,472 genera; mean AUROC, 0.745 vs. 0.701, P = 0.00836) and achieved higher mean AUROC with lower variability than all genera, although the AUROC difference was not significant (P = 0.084; **Fig. 6a**). HRDR features achieved the highest mean AUROC for both shared and unseen diseases, significantly outperforming pooled features for unseen diseases (0.702 vs. 0.651, P = 0.0195; **Fig. 6b**, **Supplementary Fig. 7a**). Excluding HRDR features, despite retaining 93.7% of genera, substantially reduced mean AUROC overall (0.745 to 0.633, P = 0.000145) and for unseen diseases (0.702 to 0.600, P = 0.00195; **Fig. 6c,d**, **Supplementary Fig. 7b**). Notably, HRDR features achieved significant above-chance prediction in all 18 external cohorts, whereas all genera, pooled features and non-HRDR genera failed in three, three and eight cohorts, respectively. Together, these results highlight cross-cohort recurrence as an effective criterion for identifying parsimonious and generalizable viral signatures of dysbiosis, supporting their potential for disease screening beyond the diseases represented during model development.

**Fig. 6.**
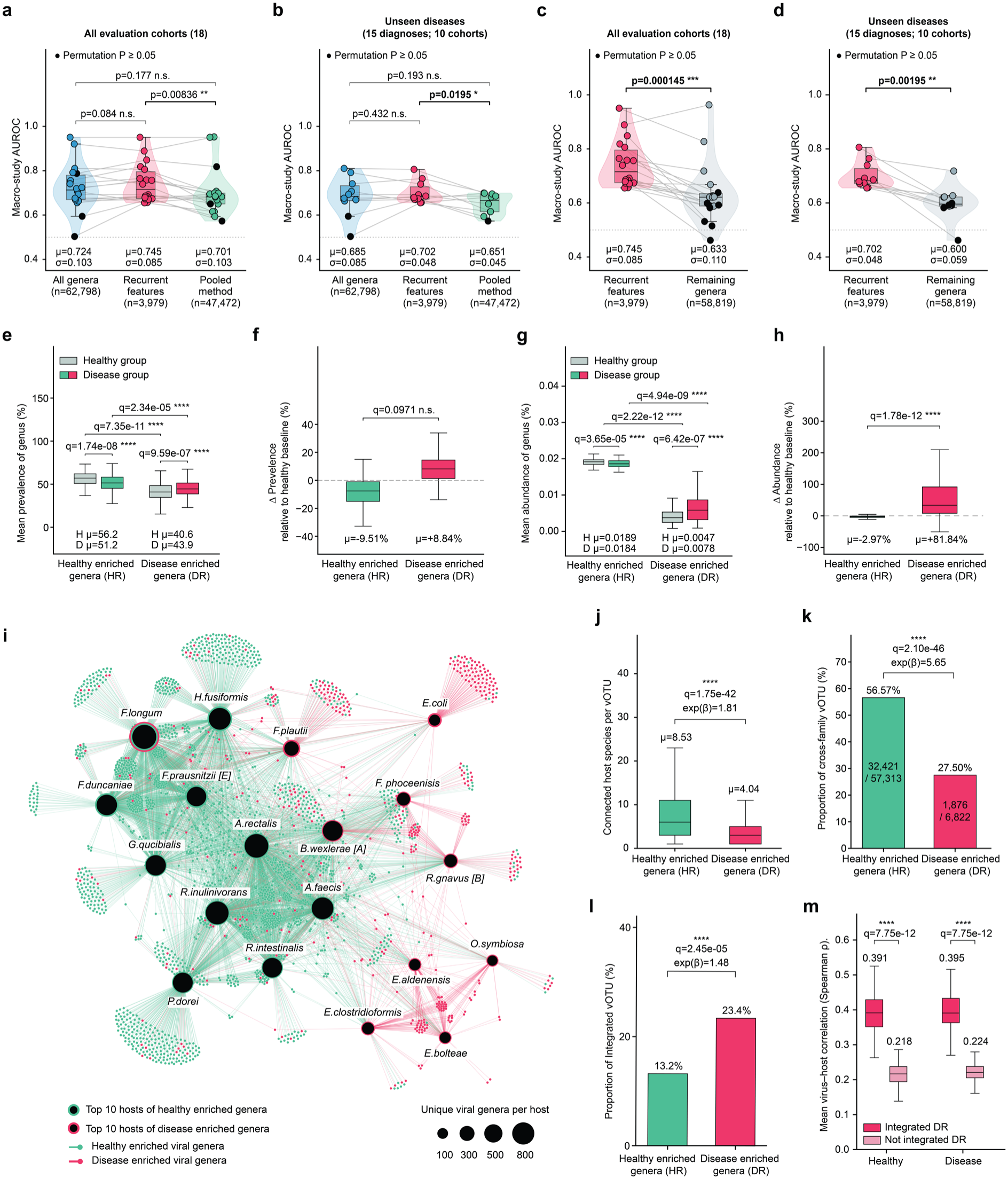
External evaluation and ecological characterization of pan-disease viral features. **a,b** Disease prediction using all genera, HRDR features or pooled features across all external cohorts **(a)** and cohorts with unseen diseases **(b)**. **c,d,** HRDR features versus remaining genera across all external cohorts **(c)** and cohorts with unseen diseases **(d)**. **e–h,** Feature prevalence **(e)**, relative prevalence changes **(f)**, mean relative abundance per genus **(g)** and relative abundance changes **(h)**. Prevalence was adjusted for sequencing depth; abundance was additionally adjusted for feature detection fraction. **i,** Host-linkage network for the top 10 hosts of each feature set. **j–l,** Linked host species per vOTU **(j)**, cross-family host associations **(k)** and integration prevalence **(l)**. **m,** Mean DR vOTU–host correlations by integration status in healthy and disease samples. Boxes show medians and IQRs; whiskers extend to observations within 1.5×IQR. (**a–h,m,** two-sided paired Wilcoxon signed-rank tests; **j–l,** two-sided Wald tests. Unadjusted *P* values for **a–d** and BH-adjusted *q* values for **e–h,j–m**. Brackets in **f,h** compare absolute change magnitudes. * *P* or *q* < 0.05, ** < 0.01, *** < 0.001, **** < 0.0001; n.s., not significant.)

### Pan-disease viral features reveal shifts in the ecological balance of the gut virome

We next examined whether HRDR features capture shared ecological characteristics of gut virome dysbiosis using 10,454 samples across 69 disease–control comparisons from the 63 cohorts included in the diversity analysis (**Methods**). Relative to the healthy baseline, HR feature prevalence decreased significantly by 9.51% in disease, whereas DR feature prevalence increased significantly by 8.84%, corresponding to absolute changes of approximately 5.0 and 3.3 percentage points, respectively (**Fig. 6e,f**). Nevertheless, healthy and disease groups shared most detected features within each comparison, with mean overlaps of 97.7% for HR features and 95.9% for DR features (**Supplementary Fig. 7c**). In contrast to these modest prevalence shifts, relative abundance changes were markedly asymmetric: HR feature abundance decreased by 2.97%, whereas DR feature abundance increased by 81.84%, with a significantly greater relative change in DR features (q = 1.78e-12; **Fig. 6g,h**). Despite this disproportionate enrichment of DR features, HR features remained significantly more prevalent and abundant per genus in both healthy and disease groups (**Fig. 6e,g**). These findings suggest that dysbiosis-associated changes in HRDR features primarily reflect a shift in ecological balance within a largely shared viral community rather than extensive differences in community membership.

To investigate the ecological basis of this imbalance, we compared the host associations and ecological traits of HR and DR features. Among their top ten hosts, HR features were significantly more frequently linked to commensals with reported beneficial effects, including *Faecalibacterium longum*, *Agathobacter rectalis* and *Roseburia inulinivorans*^57–59^ (**Fig. 6i**, **Supplementary Fig. 7d**), whereas DR features were significantly more frequently linked to *Escherichia coli* and opportunistic *Enterocloster* species, encompassing pathogenic strains or opportunistic pathogens^60,61^ (**Supplementary Fig. 7e**). Notably, *F. longum* and *Blautia wexlerae* also ranked among the leading DR hosts despite their reported beneficial effects, potentially reflecting strain-level variation in phage–host specificity^62,63^. Beyond differences in host identity, HR and DR features exhibited distinct patterns of host specialization (**Methods**). HR-associated vOTUs were linked to significantly more host species than DR-associated vOTUs (mean, 8.53 vs. 4.04; q = 1.75e-42; **Fig. 6j**) and were more likely to have inferred host ranges spanning multiple families (56.57% versus 27.50%; OR = 5.65, q = 2.10e-46; **Fig. 6k**), indicating generalist-like and specialist-like tendencies among HR- and DR-associated vOTUs, respectively^64^.

DR-associated vOTUs also exhibited more frequent genomic integration than HR-associated vOTUs (23.4% vs. 13.2%; OR = 1.48, q = 2.45e-05; **Fig. 6l**). Within DR-associated vOTUs, integrated phages showed significantly stronger abundance correlations with their linked hosts than non-integrated phages (mean Spearman ρ = 0.391–0.395 vs. 0.218–0.224, both q = 7.75e-12; **Fig. 6m**), consistent with the co-replication of integrated phages and their bacterial hosts^65^. Together, these findings suggest that a shared ecological signature of gut virome dysbiosis across diverse diseases is a shift in balance toward specialist-like phages linked to potentially pathogenic bacteria and exhibiting more frequent genomic integration, without reversing the predominance of commensal-associated generalist-like phages.

### Viral enterotypes exhibit more consistent disease associations than bacterial enterotypes

We next examined disease-associated virome variation at the level of recurrent community configurations. Enterotypes capture recurring configurations of gut microbial communities and have been linked to diet, aging, inflammation, disease susceptibility and treatment responses^66–69^, although biological, technical and analytical variation can limit cross-study reproducibility^70^. Viral enterotypes have been associated with bacterial community composition and intestinal inflammation^71–73^, but their associations with host factors and diverse diseases remain poorly characterized. We therefore developed a framework integrating within-cohort clustering, stability assessment and cross-cohort recurrence to identify reproducible viral enterotypes (vETs) (**Supplementary Fig. 8a**; **Methods**). Using 5,457 healthy adults from 29 cohorts across 17 countries and six continents (**Supplementary Table 17**), we independently clustered genus- and family-level profiles within each cohort using Partitioning Around Medoids (PAM), with the top 500–5,000 taxa selected by prevalence and variance. Clustering quality generally favored two clusters (**Supplementary Fig. 8b**). After subsampling-based stability assessment, compositionally similar clusters were grouped across cohorts into candidate references. Based on clustering quality and population coverage, we selected the top-500-genus model (**Supplementary Fig. 8c**), yielding a reference comprising 1,780 genera and 3,169 healthy samples from 22 cohorts assigned to vET1 (n = 483) or vET2 (n = 2,686) (**Supplementary Fig. 8d**). Aggregating reference-genus abundances by family and applying MaAsLin2 identified 114 vET1 and 290 vET2 signatures (q < 0.05; prevalence ≥90% within the corresponding enterotype; **Fig. 7a**, **Supplementary Table 18**; **Methods**). The five leading signatures included Toyamaviridae, Konodaiviridae, Ludisviridae and two unresolved groups for vET1, and Alisviridae and four unresolved groups for vET2, motivating the names Toyama-vET and Alis-vET. Of the 897 genera constituting these signatures, 850 (94.8%) retained provisional HRGV_vGEN identifiers, highlighting unresolved viral diversity within recurrent community configurations. To extend enterotype assignment beyond discovery samples, we selected XGBoost, which achieved the highest macro-F1 (97.62%) among the classifiers evaluated (**Supplementary Fig. 8e**; **Methods**).

**Fig. 7.**
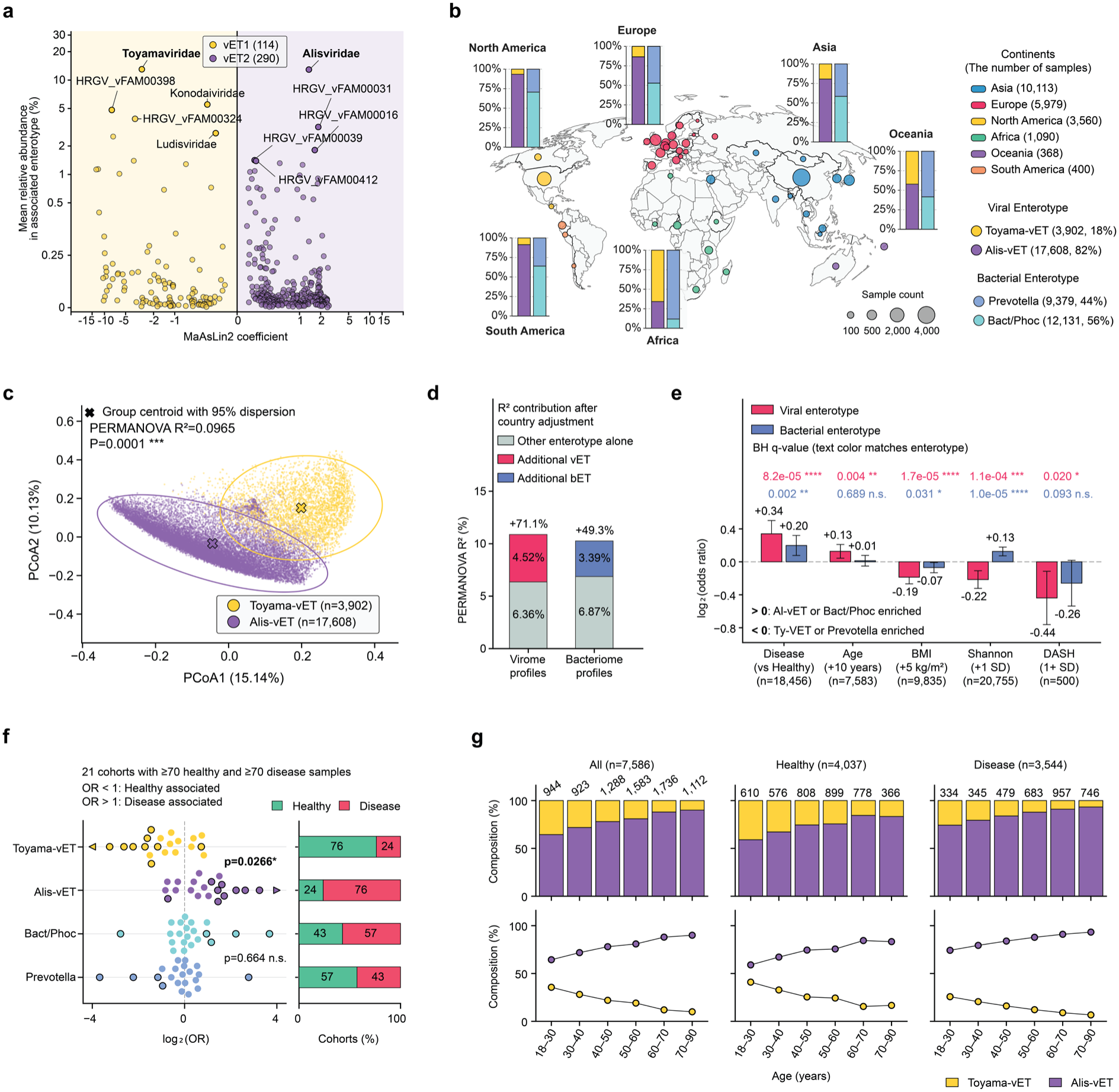
Viral enterotypes capture community variation and contextualize gut virome dysbiosis. **a,** Family-level enterotype signatures, with the five most abundant signatures per enterotype labelled. **b,** Geographic distributions of viral and bacterial enterotypes. **c,** JSD-based PCoA of viral profiles. **d,** Additional PERMANOVA R² explained by each enterotype after accounting for country and the other enterotype. **e,** Associations with host characteristics and diet, shown as log₂ odds ratios with 95% confidence intervals. **f,** Cohort-specific disease associations and their directional consistency. Black outlines indicate *P* < 0.05, and triangles indicate estimates beyond the plotted range. **g,** Viral enterotype proportions across age groups, overall and by health status. Five samples with unknown health status were included only in the overall analysis. (**c,** PERMANOVA; **e,** likelihood-ratio tests with BH correction; **f,** likelihood-ratio tests for cohort associations and two-sided binomial tests for directional consistency. * *P* or *q* < 0.05, ** < 0.01, *** < 0.001, **** < 0.0001; n.s., not significant.)

To characterize population-scale enterotype distributions, we assigned 21,510 metagenomic samples to Toyama-vET or Alis-vET and, using the bacterial Enterotyper^74^, to Prevotella-bET or Bact/Phoc-bET (**Fig. 7b; Supplementary Table 17**). Viral enterotypes were strongly skewed toward Alis-vET (82%), whereas bacterial enterotypes were more evenly distributed (44% Prevotella-bET and 56% Bact/Phoc-bET). Alis-vET predominated in North America (93.5%), South America (91.5%), Europe (86.6%) and Asia (80.6%), whereas Toyama-vET was comparatively frequent in Africa (65.8%) and Oceania (42.1%), where Prevotella-bET was also more common. Substantial within-continent variation was evident (**Supplementary Fig. 9a**):

Toyama-vET was more frequent in India than China (65.3% vs. 18.2%) and in Fiji than Australia (64.9% vs. 7.5%). In Africa, its prevalence varied from 76.9% in Cameroon and 57.7% in South Africa to 0% in Tunisia (n = 38). Across this geographically diverse population, viral enterotypes explained 9.65% of overall virome compositional variation (PERMANOVA R² = 0.0965, P = 0.0001; **Fig. 7c**). Despite geographic correspondence between viral and bacterial enterotypes, viral enterotype explained an additional 4.52 percentage points of virome variation after accounting for country and bacterial enterotype (from 6.36% to 10.88%; 71.1% relative increase; **Fig. 7d**). Conversely, bacterial enterotype explained an additional 3.39 percentage points of bacteriome variation after accounting for country and viral enterotype (from 6.87% to 10.26%; 49.3% relative increase). These findings establish viral enterotypes as a complementary ecological framework for resolving gut community structure beyond bacterial enterotypes and geography.

Previous studies linked viral community types to health and clinical outcomes^71–73^, but their broader associations with host characteristics and lifestyle remain poorly characterized. Using logistic mixed-effects models (**Methods**), we found that Alis-vET was consistently associated with disease, older age, lower microbial diversity, higher uniqueness and less healthy diet scores (**Fig. 7e**; **Supplementary Fig. 9b,c**). Bacterial enterotypes showed less coherent patterns: disease favored Bact/Phoc-bET, whereas lower alpha diversity and higher uniqueness favored Prevotella-bET, with no significant age or dietary associations. Viral enterotypes generally showed stronger associations with disease, age, alpha diversity and dietary scores, whereas antibiotic use was significantly associated only with bacterial enterotypes and showed a larger effect size. These findings suggest that viral enterotypes capture community variation more closely associated with gut dysbiosis.

Across 21 cohorts, Toyama-vET was associated with health in 76.2% of cohorts (16/21, binomial P = 0.0266), compared with 57.1% for Prevotella-bET (12/21, binomial P = 0.664; **Fig. 7f**). Viral enterotypes showed significant disease associations in more cohorts (10 vs. 5) and numerically larger effect sizes (median |log₂OR|, 1.04 vs. 0.49). Alis-vET prevalence increased with age, from 64.4% at ages 18–30 to 90.0% at ages 70–90. Similar increases occurred in healthy (59.0% to 83.3%) and disease (74.3% to 93.3%) groups, with consistently higher prevalence in disease across all age groups (**Fig. 7g**). Together, these findings indicate that viral enterotypes capture more coherent and reproducible health-associated community patterns than bacterial enterotypes, providing a complementary framework for interpreting microbiome dysbiosis.

## Discussion

The HRGV provides a unified genomic and analytical foundation for interpreting gut virome dysbiosis. Expanded genome recovery, structure-informed annotation and complementary host evidence connect previously underrepresented viral diversity to functional potential and ecological relationships. Viral binning improved the representation of huge phages, whose expanded auxiliary repertoires and broader inferred host associations offer opportunities to investigate how genome architecture influences phage–host interactions. By prioritizing patterns that recur across heterogeneous cohorts, our analytical framework identified recurrent community-wide changes and complementary disease-associated information from the gut virome and bacteriome.

Concordant viral and bacterial diversity patterns support ecological coupling^23^, whereas compositional differences were more recurrent than alpha diversity shifts, consistent with previous virome studies^1^. Viral profiles significantly improved disease discrimination beyond bacterial profiles, extending previous evidence of viral predictive value and complementarity across multiple diseases^2,75,76^. Ecological coupling thus need not imply equivalent disease associations. Virome dysbiosis primarily involved relative enrichment of a less abundant resident viral component with narrower inferred host associations and significantly more frequent genomic integration. Associations with opportunistic or potentially pathogenic bacteria suggest that prophage-mediated fitness benefits could favor bacterial persistence and expansion^77^. Prophage contributions to gut colonization^77^ and metabolic adaptation^78^, together with phage–metabolite associations^79^, provide biological context for these observations.

Enterotypes have been linked to microbial metabolic potential^66^, host inflammatory profiles^68^ and treatment responses^67^. Our findings extend these observations by linking recurrent viral enterotypes to disease, age and lifestyle across diverse populations. Alis-vET showed consistent disease associations across cohorts, increased in prevalence across older age groups and remained more prevalent in disease within each age group. Viral enterotypes thus offer a complementary framework for community stratification and interpretation of gut dysbiosis.

Several limitations warrant consideration. First, geographic sampling remains uneven, with Western populations and China overrepresented. Second, viral binning and genome filtering may limit genome recovery, while CRISPR-based host links reflect historical encounters rather than necessarily active infections. Third, cohort heterogeneity, residual confounding, compositional effects and the cross-sectional design limit ecological interpretation and causal inference. Finally, viral enterotype definitions may depend on discovery populations and analytical choices, requiring longitudinal validation across diverse populations and life stages.

## Methods

### De novo assembly of metagenomic contigs and identification of putative viral contigs

Raw reads from 15,033 published whole-metagenome sequencing samples spanning 40 countries and six continents were downloaded (**Supplementary Table 1**). Adapters and low-quality bases were removed using Trimmomatic (v0.39)^80^, followed by removal of host-derived reads through alignment to the human reference genome GRCh38 (hg38) using Bowtie2 (v2.4.5)^81^. The remaining high-quality reads were assembled into contigs primarily using metaSPAdes (v3.15.3)^6^, with MEGAHIT (v1.2.9)^7^ as an alternative.

Contigs were screened using DeepVirFinder (v1.0)^8^, VIBRANT (v1.2.1)^9^ and the prophage detection tool Phigaro (v2.3.0)^10^. DeepVirFinder predictions required a virus score ≥0.95 and *P*<0.01. The three tools yielded 18,310,288 putative viral contigs, comprising 11,494,421 from DeepVirFinder, 6,385,813 from VIBRANT and 430,054 from Phigaro. Combined predictions were clustered within each sample using the UCLUST algorithm in Vclust (v1.3.0)^82^ at 100% average nucleotide identity (ANI) and 100% coverage (COV), retaining 17,026,564 putative viral contigs that were nonredundant within samples.

### Quality filtering and validation of high-confidence viral contigs

The 17,026,564 nonredundant putative viral contigs were assessed using CheckV (v1.0.1, database v1.5)^83^ and sequentially decontaminated. Host-flanking regions were trimmed, and contigs with more host-derived than viral genes were excluded based on CheckV annotations. Predicted proteins were screened against bacterial BUSCO (v5)^84^ HMM profiles from bacteria_odb10 using hmmsearch, excluding contigs with BUSCO hits exceeding 5% of predicted genes. Integrative and conjugative elements (ICEs) were removed using a neural network classifier adapted from Camarillo-Guerrero et al.^21^, which distinguishes phages from ICEs using gene count, the proportion of hypothetical proteins and relative 5-mer frequencies. These steps retained 3,579,692 putative viral contigs.

Retained contigs were evaluated using geNomad (v1.5.0)^11^ and VirRep (v1)^12^. Positive predictions required a viral score ≥0.7 and false discovery rate (FDR) <0.05 for geNomad, and a viral score ≥0.7 for VirRep. These predictions were combined with those from DeepVirFinder, VIBRANT and Phigaro. Final contig-level viral metagenome-assembled genomes (vMAGs) required length ≥5 kbp, k-mer frequency ≤1.3 and viral predictions from at least three of the five tools. Additional quality criteria depended on provisional lifestyle assignments. Contigs identified as putatively lysogenic by any of VIBRANT, Phigaro, geNomad or CheckV were assigned to the lysogenic group, with the remainder treated as putatively lytic. Lytic contigs required complete or high-quality CheckV classifications, whereas lysogenic contigs could also be medium-quality. Complete genomes required 100% estimated completeness and inverted terminal repeats (ITRs) or direct terminal repeats (DTRs). High-quality genomes required ≥90% estimated completeness without detected ITRs or DTRs, and medium-quality genomes required ≥50% and <90% estimated completeness. Both lifestyle groups required high-confidence quality estimates. Contigs with CheckV warnings indicating a genome length 1.5 times longer than expected or absence of viral genes were excluded.

Provisional lifestyle assignments guided quality filtering and binning eligibility. Final assignments were determined separately as described in “*Lifestyle assignment of human gut viral genomes.*” Filtering yielded 228,851 final contig-level vMAGs. The remaining 3,350,841 putative viral contigs failed one or more individual-vMAG criteria and were subsequently assessed for binning eligibility.

### Viral binning and quality filtering of high-confidence viral bins

The remaining 3,350,841 putative viral contigs were screened for binning eligibility, requiring length ≥2 kbp, k-mer frequency <1.5 and viral predictions from at least two of the five tools (DeepVirFinder, VIBRANT, Phigaro, geNomad and VirRep). Contigs provisionally identified as lysogenic by VIBRANT, Phigaro, geNomad or CheckV were excluded. Contamination was assessed before binning at the individual contig level. Host-flanking regions were manually removed using CheckV host coordinates, and CheckV was rerun to confirm zero estimated contamination for each retained contig. These steps yielded 2,594,036 eligible contigs.

Reads were aligned to eligible contigs within each sample using Bowtie2 (v2.4.5), and contig depth was calculated using *jgi_summarize_bam_contig_depths* in MetaBAT2 (v2.15)^13^. Binning with MetaBAT2, SemiBin2 (v1.5.1)^14^ and vRhyme (v1.1.0)^15^ yielded 699,274, 338,385 and 608,955 putative viral bins, respectively. All 1,646,614 redundant bins contained at least two contigs and underwent quality assessment.

For CheckV assessment, constituent contigs were concatenated with 50-N spacers between adjacent contigs. CheckV was modified to run Prodigal with -m, preventing gene predictions across runs of Ns, and to correct genome length by subtracting 50 × (number of constituent contigs − 1) bp from the concatenated length. Bins required corrected length ≥5 kbp, k-mer frequency ≤1.3, a CheckV classification of medium-quality or higher with high confidence, and zero estimated contamination. These criteria retained 397,000 redundant bins, while the remaining 1,249,614 were reserved for contig-level vMAG recovery.

Within each sample, bins sharing identical constituent contigs were consolidated using unweighted pair group method with arithmetic mean (UPGMA) clustering, with distances based on shared-contig counts. Representatives were selected using the composite quality score, yielding 182,438 nonredundant bins.

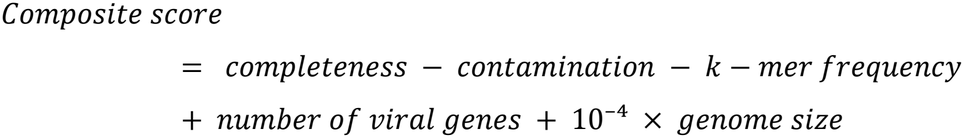

Consolidated bins were validated using geNomad and VirRep, with viral scores averaged across constituent contigs. Final bin-level vMAGs required both a geNomad mean viral score ≥0.7 with FDR <0.05 and a VirRep mean viral score ≥0.7. Validation retained 172,725 bin-level vMAGs, while 9,713 bins failed these criteria.

The 1,249,614 bins that failed quality filtering and 9,713 that failed final validation were disassembled into constituent contigs to recover medium-quality, high-confidence contig-level vMAGs provisionally classified as lytic. Recovery required contig length ≥5 kbp, k-mer frequency ≤1.3, viral predictions from at least three of the five tools, a medium-quality CheckV classification with high confidence, zero estimated contamination and no CheckV warnings. This recovered 44,662 additional contig-level vMAGs.

The 228,851 initially retained contig-level vMAGs, 172,725 bin-level vMAGs and 44,662 recovered contig-level vMAGs together constituted 446,238 de novo vMAGs.

### Integration of external human gut virome catalog and consolidation of the pipeline

Three external catalogs were incorporated, comprising 120,568 bin-level vMAGs from the Chinese Gut Viral Reference (CGVR)^17^, 31,395 contig-level vMAGs from the Japanese Virome Database (JVD)^16^ and 873,994 contig-level vMAGs from the Unified Human Gastrointestinal Virome (UHGV)^5^. CGVR genomes were supplied as concatenated bin sequences and processed as single sequences through the contig-level filtering workflow.

All sequences were screened using DeepVirFinder, VIBRANT, Phigaro, geNomad and VirRep. Positive predictions required a viral score ≥0.95 and *P* <0.01 for DeepVirFinder, a viral score ≥0.7 and false discovery rate (FDR) <0.05 for geNomad, and a viral score ≥0.7 for VirRep. Predictions from these three tools were counted only when their respective thresholds were met.

Sequences underwent the decontamination procedures described above. CheckV-annotated host-flanking regions were removed, and sequences were retained only if they contained more viral than host-derived genes. Sequences with a BUSCO ratio ≥5% or classified as integrative and conjugative elements were excluded. Subsequent contig-level filtering required length ≥5 kbp, k-mer frequency ≤1.3, positive predictions from at least three of the five tools, zero CheckV-estimated contamination and no CheckV warnings. Regardless of provisional lifestyle, sequences required complete, high-quality or medium-quality CheckV classifications with high-confidence quality estimates. Filtering retained 411,051 vMAGs, comprising 45,914 from CGVR, 24,757 from JVD and 340,380 from UHGV.

Combining these external genomes with 446,238 de novo vMAGs established the Human Reference Gut Virome (HRGV), containing 857,289 vMAGs of at least medium quality with high-confidence quality estimates. Of these, 412,697 were complete or high-quality, comprising 195,168 de novo, 24,025 CGVR, 10,394 JVD and 183,110 UHGV vMAGs. The remaining 444,592 medium-quality vMAGs comprised 251,070 de novo, 21,889 CGVR, 14,363 JVD and 157,270 UHGV genomes.

### Lifestyle assignment of human gut viral genomes

Lifestyles were assigned to the 857,289 HRGV genomes using host integration evidence and lysogeny-associated features. Average nucleotide identity (ANI) and coverage (COV) between HRGV genomes and 155,211 bacterial and archaeal genomes from Human Reference Gut Microbiome 2 (HRGM2)^42^ were calculated using skANI (v0.1.4)^85^ with -c 30 -m 300 --learned-ani --robust. Matches meeting 99% ANI and 99% COV thresholds were considered integration evidence, identifying 224,880 viral genomes integrated into 58,071 HRGM2 genomes. These viral genomes were assigned a lysogenic lifestyle.

Genomes without qualifying integration matches were assigned a lysogenic lifestyle if they met at least two of three criteria, namely prophage prediction by at least one of CheckV, VIBRANT, Phigaro or geNomad, an integrase gene, and at least one integration-associated accessory gene. Accessory annotations included Cox-like excisionase and repressor, excisionase, excisionase and transcriptional regulator, recombination directionality factor, and site-specific recombination directionality factor (RDF). These criteria identified 219,259 additional lysogenic genomes. Overall, 444,139 genomes were assigned a lysogenic lifestyle and the remaining 413,150 a lytic lifestyle (**Supplementary Table 8**).

### Clustering of viral operational taxonomic units (vOTUs)

Viral operational taxonomic units (vOTUs) were delineated using the framework applied to the Mouse Reference Gut Virome (MRGV)^52^. To reduce the pairwise distance matrix, genomes were temporarily dereplicated within each source collection. Pairwise average nucleotide identity (ANI) and coverage (COV) were calculated using skANI (v0.1.4) with -c 30 -m 300 --robust --learned-ani, followed by unweighted pair group method with arithmetic mean (UPGMA) clustering at 99.9% ANI and 99.9% COV. Representatives were selected using the composite score described in “*Viral binning and quality filtering of high-confidence viral bins”*.

This retained 382,572 representatives from 446,238 de novo genomes, 244,193 from 340,380 UHGV genomes, 21,693 from 24,757 JVD genomes and 42,789 from 45,914 CGVR genomes.

The 691,247 representatives were pooled and clustered using UPGMA at 95% ANI and 85% COV, yielding 251,038 species-level vOTUs. Temporarily dereplicated genomes were assigned to the vOTU containing their representative, restoring membership for all 857,289 HRGV genomes.

A final representative was selected from all members of each vOTU by summing major and minor scores. The major score combined mean within-vOTU centrality, estimated completeness, genome quality and completeness estimation method.

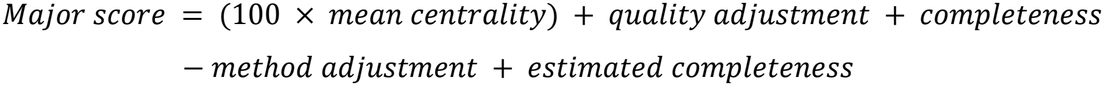

Quality adjustments were 5, 3 and 0 for complete, high-quality and medium-quality genomes, respectively. Completeness-method adjustments were −5 for HMM-based estimates and +5 for high-confidence DTR- or ITR-based assessments.

The minor score combined viral gene count, within-cluster pairwise similarity and genome length. For each candidate, pairwise comparisons were classified as passing both 95% ANI and 85% COV thresholds, returning nonzero similarity but failing either threshold, or returning zero similarity. The percentage of comparisons in each category was used to calculate the minor score.

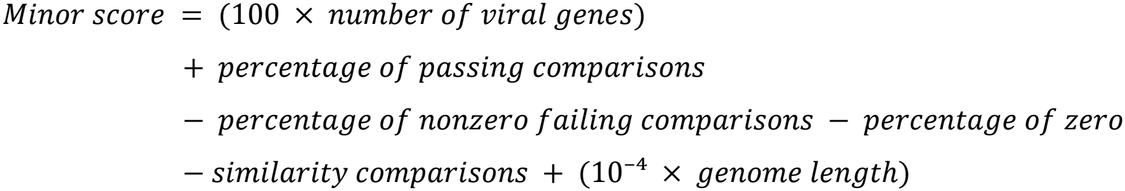

The genome with the highest combined score in each vOTU was selected, yielding 251,038 species-level representatives.

Genus- and family-level thresholds were calibrated against 17,766 ICTV reference genomes from VMR_MSL40.v1^18^. Pairwise average amino acid identity (AAI) and gene-sharing percentages were calculated using DIAMOND (v2.0.15)^86^, and UPGMA performance was evaluated across threshold combinations. At each rank, true positives were genome pairs sharing both an ICTV taxon and a cluster, false positives shared a cluster but differed in taxon, false negatives shared a taxon but differed in cluster, and true negatives differed in both.

Thresholds maximizing the F1-score were selected (**Supplementary Table 4**). Genus-level thresholds of 38.5% AAI and 49.5% gene sharing achieved recall 0.878 and F1-score 0.808. Family-level thresholds of 16% AAI and 25% gene sharing achieved recall 0.820 and F1-score 0.845. Applying these thresholds to the 251,038 species-level representatives using UPGMA yielded 74,006 genus-level and 25,243 family-level clusters (**Supplementary Table 5**).

### Taxonomic annotations of HRGV species-level vOTUs

The 857,289 HRGV genomes were compared with 17,766 ICTV reference genomes from VMR_MSL40.v1. Species-level assignments used average nucleotide identity (ANI) and coverage calculated with skANI, while higher-rank assignments used average amino acid identity (AAI) and gene-sharing percentages calculated with DIAMOND. Ranks unresolved by ICTV comparisons were supplemented using uhgv-classify, replacing BLASTN (BLAST+ v2.16.0)^87^ with skANI to support multi-FASTA comparisons. ICTV assignments took priority, and more specific UHGV assignments were accepted when the classifications agreed at their most specific shared rank.

Genome-level assignments were consolidated into vOTU classifications, requiring at least 70% of member genomes to support the same taxon at each rank. By their most specific assigned rank, the 251,038 species-level vOTUs comprised 195,972 classified at class, 38,515 at family, 11,005 at genus, 3,132 at order, 2,158 at species and 11 at kingdom, with 245 remaining unclassified (**Supplementary Table 6**).

### Rarefaction analysis on HRGV taxonomic clusters

Rarefaction analysis included 251,038 species-level, 74,006 genus-level and 25,243 family-level HRGV clusters. At each sampling depth, 100 genome subsets were randomly sampled without replacement using a master seed of 358. Sampling depths increased by 10 genomes up to 1,000, by 100 from 1,000 to 10,000, by 500 from 10,000 to 100,000 and by 1,000 thereafter. Curves represented mean cluster counts across the 100 subsets at each depth.

Heaps’ law and an asymptotic model^88^ were fitted using curve_fit in SciPy (v1.17.1)^89^ with Python (v3.11.14). Heaps’ law characterized cluster accumulation with increasing genome sampling, while the asymptotic model estimated the theoretical maximum cluster count at each rank. Theoretical saturation (%) was calculated as the observed cluster count at maximum sampling depth divided by the corresponding asymptotic estimate, multiplied by 100 (**Supplementary Table 7**).

### Taxonomic comparison of human gut virome diversity and identification of catalog-specific vOTUs

Genome-level comparisons included 433,108 UHGV genomes with estimated completeness ≥50%, selected from the original 873,994 genomes, and all 857,289 HRGV genomes. Species-level comparisons used 98,354 UHGV representatives classified as medium-quality or higher, selected from 168,536 UHGV species-level vOTUs.

HRGV specificity was evaluated for 123,572 species-level vOTUs composed exclusively of genomes assembled de novo in this study. All member genomes, including representatives, were compared against 696,299 reference genomes comprising 93,462 from the Chinese Gut Virus Catalogue (cnGVC), 17,766 ICTV references, 433,108 UHGV genomes with estimated completeness ≥50%, 31,395 JVD genomes and 120,568 CGVR genomes. UHGV specificity was evaluated by comparing all members of the 98,354 selected UHGV vOTUs, including representatives, against all genomes from HRGV, cnGVC, JVD, CGVR and the ICTV reference collection. Pairwise ANI and COV were calculated using skANI (v0.1.4) with -c 30 -m 300 --robust --learned-ani.

In both analyses, a vOTU was considered shared if any member matched a reference genome at 95% ANI and 85% COV, and catalog-specific if no member had a qualifying match. These criteria identified 73,792 HRGV-specific vOTUs among 123,572 candidates and 12,995 UHGV-specific vOTUs among 98,354 evaluated, relative to the reference collections examined (**Supplementary Table 10**).

### Read classification benchmarking between HRGV and UHGV

Read classification was compared across sequencing strategies, age groups and disease status using 695 human gut metagenomic samples from six cohorts (**Supplementary Table 11**). These comprised 275 virus-like particle (VLP) sequencing samples and 420 bulk metagenomic samples.

Each strategy included two adult cohorts and one pediatric cohort, comprising 204 adult and 71 pediatric VLP samples, and 297 adult and 123 pediatric bulk samples. All cohorts included controls and participants with disease, enabling comparisons across clinical backgrounds within cohorts. Adapters and low-quality bases were removed using Trimmomatic (v0.39), followed by host-read removal through alignment to GRCh38 (hg38) using Bowtie2 (v2.4.5). Remaining reads were aligned using Minimap2 (v2.28)^90^ with default parameters against 251,038 HRGV and 98,354 UHGV species-level representatives of medium quality or higher. Additional comparisons used representatives of the 73,792 HRGV-specific and 12,995 UHGV-specific vOTUs identified as described in “*Taxonomic comparison of human gut virome diversity and identification of catalog-specific vOTUs*”. To reduce spurious or ambiguous mappings, only primary, properly paired alignments with SAM flag pairs 99/147 or 163/83 were retained, excluding secondary and supplementary alignments. Comparisons used two-sided paired Wilcoxon signed-rank tests with Benjamini–Hochberg correction.

### Phylogenetic tree inference of Caudoviricetes viruses

Among 242,894 HRGV species-level vOTUs assigned to Caudoviricetes, terminase large subunit (TerL) sequences were retrieved from representative genomes or, when absent, another member genome of the same vOTU where available. This recovered TerL sequences from 210,466 vOTUs. Sequences were clustered using MMseqs2 (v17)^91^ linclust with --min-seq-id 0.99 -c 0.9 --cov-mode 0, yielding 92,056 clusters. Cluster representatives were aligned using MAFFT (v7.525)^92^ with --localpair --maxiterate 16, and the alignment was trimmed using ClipKIT (v2.7.0)^93^ with -m smart-gap. A phylogenetic tree was inferred using FastTree (v2.1.11)^94^ with -wag -gamma -mlacc 2 -slownni. The tree was expanded to include all 210,466 TerL-containing vOTUs by incorporating those associated with each TerL cluster using ETE (v3.1.3)^95^, then visualized using iTOL (v6)^96^.

### Construction of human gut viral protein database

Protein-coding sequences were predicted using Prodigal-gv (v2.10.0)^11^ within Pharokka^28^. Translated sequences were searched against PHROG (v4)^29^, CARD (v3.2.8)^97^ and VFDB (downloaded 19 January 2024)^98^ using MMseqs2 (v17). Homology-based annotation followed Pharokka defaults, using -e 1E-05 -s 8.5 for PHROG and --min-seq-id 0.8 -c 0.4 -s 8.5 for CARD and VFDB, with the default coverage mode --cov-mode 0. Transfer-messenger RNA (tmRNA), transfer RNA (tRNA) and CRISPR spacers were identified using ARAGORN (v1.2.41)^99^, tRNAscan-SE (v1.4)^100^ and minCED (v0.4.2)^101^, respectively.

Sequence-based annotations were complemented by structural comparisons. ProstT5 (v0.0.1)^26^ generated 3Di structural representations of predicted proteins, which were searched against the Phold database using Foldseek (v9.427df8a)^27^. This database integrated PHROG, CARD, VFDB, DefenseFinder (available on 31 January 2024)^102^, acrDB^103^ and Netflax^104^.

The 54,235,010 predicted proteins were organized into homologous groups through hierarchical MMseqs2 linclust clustering at 100%, 90%, 70%, 50% and 30% amino acid sequence identity, with a minimum alignment fraction of 80% (-c 0.8 --cov-mode 0). These thresholds yielded 14,011,230, 4,952,400, 2,959,662, 2,285,945 and 2,059,903 protein clusters, respectively.

### Estimation of abundance and prevalence of human gut viruses

De novo assemblies contributed 446,238 of the 857,289 HRGV genomes, approximately 52% of the catalog. To extend abundance and prevalence estimates beyond assembly-associated samples, 16,686 additional metagenomes were combined with 14,722 samples used for de novo assembly, yielding 31,408 samples (**Supplementary Table 12**).

Adapters and low-quality bases were removed using Trimmomatic (v0.39), followed by host-read removal through alignment to GRCh38 (hg38) using Bowtie2 (v2.4.5). Remaining reads were classified using Kraken2 (v2.1.3)^105^ against all 857,289 HRGV genomes at a confidence threshold of 0.4. Genome coverage was estimated from unique minimizer profiles, retaining genomes with estimated coverage ≥10%. Classified read counts were redistributed among retained genomes using Bracken (v3.0.1)^106^. Relative abundances were calculated by dividing redistributed counts by genome length and normalizing these values to sum to one within each sample.

### Comparison of human gut viral functional repertoire to external virome catalogs

HRGV protein clusters defined at 50% amino acid sequence identity (PC50) were compared with those from ICTV, UHGV, cnGVC, JVD and CGVR to assess functional repertoire expansion. UHGV contributed all 37,443,649 publicly available gene sequences from 873,994 genomes, including low-quality and undetermined-quality genomes. Protein-coding sequences were predicted using Prodigal-gv for the other collections, yielding 1,306,140 sequences from 17,766 ICTV genomes, 8,115,596 from 93,462 cnGVC genomes, 18,159,088 from 120,568 CGVR genomes and 2,504,011 from 31,395 JVD genomes.

Proteins from each external collection were independently clustered using the hierarchical procedure applied to HRGV. MMseqs2 linclust was run sequentially at 100%, 90%, 70% and 50% amino acid sequence identity (--min-seq-id 1.0, 0.9, 0.7 and 0.5), with a minimum alignment fraction of 80% (-c 0.8). This yielded 247,466 ICTV, 1,794,527 UHGV, 854,955 cnGVC, 230,022 JVD and 1,927,712 CGVR PC50 clusters.

External PC50 representatives were pooled with representatives of the 2,285,945 HRGV PC50 clusters and jointly clustered using MMseqs2 linclust with --min-seq-id 0.5 -c 0.8. Clusters were designated HRGV-specific only if they contained exclusively HRGV representatives and all underlying member proteins originated from genomes assembled de novo in this study. These criteria identified 662,387 HRGV-specific PC50 clusters.

### Host prediction for human gut viral genomes

Hosts of the 857,289 HRGV genomes were inferred from CRISPR spacer matches and genomic integration evidence. MinCED (v0.4.2)^101^ extracted 2,382,398 spacers from 155,211 HRGM2 bacterial and archaeal genomes. Spacers were searched against all HRGV genomes using BLASTN (BLAST+ v2.16) with -dust no -word_size 7. Of 702,509,876 initial hits, 106,848,996 met the requirements of ≤1 mismatch, ≥95% sequence identity, ≥95% spacer alignment fraction and gap openings <5% of spacer length. These matches linked 736,346 viral genomes to 78,332 HRGM2 genomes.

Integration evidence was identified using skANI with -c 30 -m 300 --learned-ani --robust, retaining matches with ANI ≥99% and COV ≥99%. This yielded 3,168,515 virus–host associations involving 224,880 viral and 58,071 host genomes. Combining both evidence sources assigned hosts to 776,884 HRGV genomes, linking them to 104,898 host genomes. For vOTU-level analyses, assignments were aggregated across member genomes, and hosts were assigned at the most specific taxonomic rank supported by ≥70% consensus.

### Analysis of host range based on linkage evidence

Host range was evaluated for 776,884 viral genomes spanning 229,650 vOTUs with at least one host connection supported by CRISPR spacer matching or prophage integration. For CRISPR-based connections, each pair of host species spanning different genera, families or orders required ≥5 distinct viral genomes, each linked to both species. This threshold increased to ≥10 distinct viral genomes for host-species pairs spanning different classes or phyla. No additional minimum support was required for connections within a single strain, a single species or the same genus. For integration-based connections, one viral genome linked to both host species was sufficient because integration directly linked viral and host genome sequences.

The broadest supported host ranges spanned phyla for 165,577 genomes, classes for 1,572, orders for 79,023, families for 93,051, genera for 161,583 and species within a genus for 126,600. The remaining genomes were linked to multiple strains within one species (96,910) or a single strain (52,568).

### Associations of genome size with auxiliary proteins, host breadth and integration

Genome length and auxiliary protein (AUX) counts were assessed in 833,442 genomes ≥10 kbp, including zero-AUX genomes, using two-sided Spearman and Pearson correlations on untransformed values. AUX counts represented unique protein clusters annotated to the PHROG category “moron, auxiliary metabolic gene and host takeover.” AUX product prevalence was compared between genomes ≥200 kb (n = 2,543) and 10–200 kb (n = 830,899) using two-sided Fisher exact tests with Benjamini–Hochberg correction across 159 products.

Among host-linked genomes, huge phages (≥200 kb, n = 2,246) and non-huge phages (≥10 kbp and <200 kb, n = 754,808) were compared using two-sided Fisher exact tests for enrichment of broad host linkage (≥2 host families), ≥2 DNA methyltransferase copies, reverse-transcriptase hits to diversity-generating retroelement-derived references and tRNA modules (≥2 consecutive tRNA annotations separated by ≤500 bp). All tests used SciPy (v1.17.1).

### Disease-associated microbial diversity and classification

The analysis included 10,510 samples from 63 cohorts within the 31,408-sample collection (**Supplementary Table 14**). Diversity analyses excluded 56 samples from three cohorts based on disease definitions, retaining 10,454 unique samples across 69 disease–healthy comparisons with ≥20 samples per group.

Viral and bacterial profiles were generated using Kraken2 databases containing 251,038 HRGV and 4,824 HRGM2 representative genomes, respectively. To exclude bacterial reads from viral profiles, reads were first classified against HRGM2, and unclassified reads retrieved using --unclassified-out were classified against HRGV. The reverse procedure excluded viral reads from bacterial profiles. Integrated-virus profiles used a dedicated database containing 224,880 integration-supported HRGV genomes representing 27,652 vOTUs. Classification used a confidence threshold of 0.2 and a 10% minimizer-based genome coverage filter before Bracken abundance estimation. Counts were normalized by genome length, converted to within-profile relative abundances and aggregated by genus. Combined profiles concatenated separately normalized profiles without rescaling.

Phanta^107^ profiles were generated using its Snakemake workflow following official guidelines and default analytical parameters, with the UHGGv2–UHGV MQ+ database containing 418,891 viral and 16,735 prokaryotic genomes. Kraken2 used confidence 0.1 and minimizer-based coverage thresholds of 10% for viruses and 1% for bacteria and archaea. Bracken used a read length of 150 bp and a minimum classified-read count of 10. The workflow normalized counts by median species genome length to produce relative_taxonomic_abundance.txt, which was aggregated by genus using sum_corrected_relab_to_higher_level.py. Viral taxa were extracted without renormalization.

Alpha diversity comprised Shannon entropy and Gini–Simpson diversity. Beta diversity comprised Bray–Curtis and Kendall dissimilarity, with the latter defined as (1 − τᵦ)/2, calculated using SciPy (v1.17.1). Sample uniqueness was the minimum dissimilarity to another sample within the same disease–healthy comparison. PERMANOVA and dispersion analyses used *vegan* (v2.7-3) in R (v4.5.2) with 9,999 label permutations. Dispersion was the mean bias-adjusted distance to the group spatial median.

Disease prediction used genus-level relative abundances and XGBoost (v3.2.0) with 1,000 trees, maximum depth 4, learning rate 0.05, and per-tree sample and feature subsampling fractions of 0.5 and 0.7, respectively, to limit overfitting. Within-cohort prediction included all 10,510 samples from 63 cohorts, pooling disease labels into one disease class per cohort. Stratified fivefold cross-validation used identical splits across profiles, with cohort performance calculated as mean AUROC across the five held-out folds. Leave-one-cohort-out (LOCO) models were trained on the remaining cohorts for the same disease and evaluated in the held-out cohort.

Markers were selected exclusively within each training set using MaAsLin2 (v1.8.0) at *q* <0.05, with study as a random effect in LOCO analyses. Relative abundances of selected features were used to train XGBoost models evaluated on held-out folds or cohorts. Folds with no significant markers in either profile were excluded; otherwise, a profile without markers used a constant baseline prediction equal to the training-set disease prevalence. Within-cohort performance was averaged across retained matched folds, yielding 56 evaluable cohorts. Marker counts were the numbers of selected genera, averaged across five training folds within cohorts or determined from pooled training cohorts for each LOCO analysis. HRGV-to-Phanta marker-count ratios were calculated as log₂[(HRGV count + 0.5)/(Phanta count + 0.5)], using a 0.5 pseudocount to accommodate zeros. Disease–healthy differences in alpha diversity and uniqueness were tested using two-sided Mann–Whitney U tests, with Cliff’s δ as the effect size. Matched comparison-level estimates and prediction AUROCs were compared using two-sided paired Wilcoxon signed-rank tests. Benjamini–Hochberg correction was applied across the 69 comparisons separately for each profile and metric, and within the corresponding families of paired tests.

### Extraction of healthy- and disease-associated human gut viral features

The discovery dataset comprised 8,876 whole-metagenome sequencing samples with age metadata, including 3,144 healthy and 5,732 disease samples from 60 studies covering 39 disease conditions, 25 countries and six continents (**Supplementary Table 15**). Reads were classified against 251,038 HRGV species-level representatives using Kraken2 at confidence 0.2. vOTUs with ≥10% genome coverage estimated from unique minimizer profiles were retained for Bracken read redistribution. Counts were normalized by genome length, total-sum scaled within samples and aggregated by genus, retaining genera with ≥5% prevalence.

A total of 1,555 evaluation folds were constructed from studies containing both healthy and disease samples. Each fold held out four studies representing distinct countries, continents and disease conditions, with the remaining studies used for training. MaAsLin2 associations were assessed exclusively within training sets, with disease status and age as fixed effects and study accession as a random effect. Features with *q* <0.05 were used to train XGBoost classifiers (v3.2.0), designating healthy samples as the positive class. Performance in the four held-out studies was evaluated using AUROC and AUPR calculated with scikit-learn (v1.7.2).

Feature recurrence was weighted by predictive performance. AUROC and AUPR were normalized relative to their chance baselines.

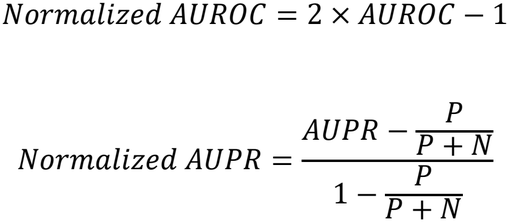

Here, *P* and *N* denote the numbers of healthy and disease evaluation samples, respectively. The weight for fold *i* was the mean of the normalized metrics after truncating negative values to zero.

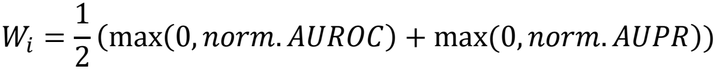

The weighted recurrence score for feature A was calculated across *K* = 1,555 folds.

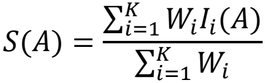

*Iᵢ(A)* equaled 1 when feature A was associated with disease status at *q* <0.05 in fold *i* and 0 otherwise. Scores ranged from 0 to 1, with higher values indicating more consistent selection in folds with stronger predictive performance. Of 6,398 features significant in at least one fold, 6,294 had consistent regression coefficient directions across all folds in which they were significant. Ranking these features by weighted recurrence score and applying an elbow-based cutoff selected 3,979 recurrent features, comprising 3,233 health-enriched and 746 disease-enriched viral genera (**Supplementary Table 16**).

External validation included 2,363 samples, comprising 1,029 healthy and 1,334 disease samples, from 18 independent studies covering 21 disease conditions, nine countries and four continents. Of these, 15 disease conditions and four countries were absent from discovery. External samples underwent the same preprocessing, taxonomic profiling and abundance normalization. An XGBoost classifier trained on the 3,979 features across all 8,876 discovery samples was evaluated on the corresponding external profiles. Performance was calculated separately for each study and macro-averaged across studies. Significance was assessed using 1,000 permutations of disease labels within each study, with *P* <0.05 considered significant.

### Characterization of pan-disease feature and host associations

Health-enriched (HR, 3,233 genera) and disease-enriched (DR, 746 genera) features were assessed across 69 disease–healthy comparisons comprising 10,454 samples from 63 cohorts. Per-sample feature prevalence was calculated as 100 × detected feature count/feature-set size. Mean relative abundance per genus was the summed feature relative abundance divided by the same feature-set size. Models were fitted separately within each comparison and feature group using lm in R *stats* (v4.5.3). Prevalence was adjusted for sequencing depth, while abundance was additionally adjusted for the sample-level prevalence of the corresponding feature set.

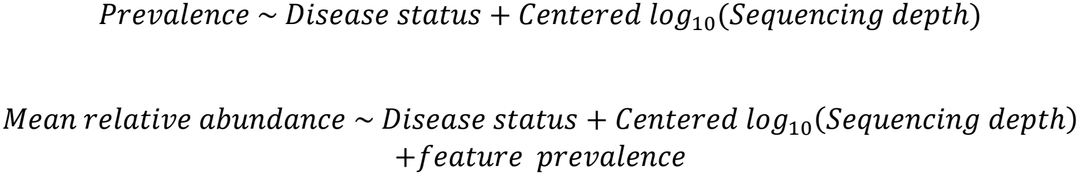

Adjusted healthy and disease means were estimated at the within-comparison mean log10 sequencing depth and, for abundance, the mean feature prevalence. Relative changes were calculated separately for each comparison.

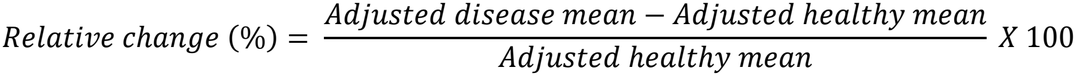

Adjusted estimates were compared across matched comparisons using two-sided Wilcoxon signed-rank tests with Benjamini–Hochberg correction within each test family using the R package *stats (v4.5.3)*.

Bacterial host species were ranked separately for HR and DR by the number of linked viral genera using deduplicated links from detected vOTU representatives. The top 10 hosts per group were displayed as percentages of host-linked genera in that group. Their union comprised 19 host species, 2,691 viral genera and 7,577 edges, visualized using NetworkX (v3.6.1)^108^ and Matplotlib (v3.10.8). A two-stage spring_layout procedure (seed = 358) positioned hosts using Jaccard similarities between linked genus sets (k = 0.7, 400 iterations), then positioned viral nodes with hosts fixed (k = 0.12, 180 iterations). Host node sizes represented linked viral-genus counts, while viral nodes and edges were colored by feature group.

Host analyses included vOTU representatives detected in ≥1 of the 10,454 samples across 63 cohorts, counting each representative once and assigning HR or DR status by viral genus. Host species linked to ≥2 distinct viral genera were retained, and representatives without retained links were excluded. Host-species counts were compared between 57,274 HR and 6,796 DR representatives using a zero-truncated negative binomial mixed model, and cross-family host range was compared between 57,313 HR and 6,822 DR representatives using a binomial logistic mixed model. Integration was compared using a binomial logistic mixed model among eligible HRDR representatives. Models were fitted using *glmmTMB* (v1.1.14) in R (v4.4.3), with viral genus as a random intercept.

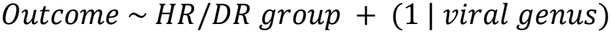

Within each cohort, Spearman correlations between DR-associated vOTU and linked bacterial host relative abundances were calculated separately in healthy and disease samples using SciPy (v1.17.1), including zeros. Hosts were required to link to ≥2 distinct viral genera across HR and DR combined. Signed correlations were averaged across eligible hosts per vOTU, then equally across eligible vOTUs by integration status. The resulting 63 paired cohort means were compared using two-sided Wilcoxon signed-rank tests with Benjamini–Hochberg correction.

### Identification of recurrent viral enterotypes and signatures of viral enterotypes

Viral enterotypes were identified from genus- and family-level relative abundances in 5,457 healthy adult representative samples from 29 cohorts, 17 countries and six continents (**Supplementary Table 17**). Eligible cohorts contained ≥80 healthy adults, defined by age ≥18 years or adult/elderly annotations when numerical age was unavailable. Pediatric samples and unresolved age conflicts were excluded.

Within each cohort and taxonomic level, features were ranked by prevalence × sample variance using NumPy (v2.4.2) and pandas (v2.3.3), retaining up to 500, 1,000, 3,000 or 5,000 positively ranked features. Partitioning Around Medoids clustering used *cluster* (v2.1.8.2) in R (v4.5.2) and custom square-root Jensen–Shannon-type dissimilarities, replacing zeros with 10⁻⁶ without renormalizing selected profiles. K = 2–10 was selected by maximizing mean silhouette × distance-based Calinski–Harabasz (CH) index. Stability assessment repeated clustering and K selection in 100 subsamples containing 80% of each cohort, with features fixed. Cohorts passed if ≥60% of subsamples recovered the original K and mean adjusted Rand index against corresponding full-cohort assignments was ≥0.60, calculated using scikit-learn (v1.6.1).

Cluster mean-abundance profiles across the union of features selected in passing cohorts underwent constrained average-linkage clustering. Settings comprised six distance cutoffs (0.10– 0.35), four dominant-feature definitions (top 100 features or top 5%, 10% or 20% of selected features) and five overlap thresholds (50–90%). Merging required no overlapping cohorts, mean between-group dissimilarity meeting the cutoff and every cross-group cluster pair meeting the dominant-feature overlap threshold. Groups spanning ≥3 cohorts were recurrent, with the largest two or three defining candidate K = 2 or K = 3 references. Across taxonomic levels and feature settings, 1,920 evaluations yielded 240 unique references, ranked separately by taxonomic level and K using the following equations.

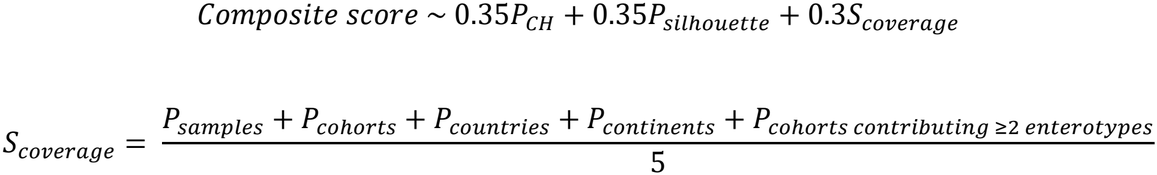

Here, *P* denotes the percentile rank within each taxonomic level and K. Coverage metrics counted retained samples, cohorts, countries, continents and cohorts contributing ≥2 enterotypes, balancing separation and stability with sample and geographic coverage. The highest-ranked candidate per category yielded four finalists. The primary top-500 genus-level K = 2 model also maximized silhouette × CH among genus-level K = 2 candidates, comprising 1,780 genera and 3,169 samples assigned to VET1 (n = 483) or VET2 (n = 2,686).

Four assignment methods underwent identical cohort-grouped stratified tenfold cross-validation using scikit-learn (v1.6.1), with fixed reference labels and features. Macro-F1 scores were 97.43% for nearest mean-profile, 97.17% for nearest median-profile, 97.17% for minimum mean pairwise dissimilarity and 97.62% for XGBoost (v3.2.0). XGBoost was refitted on all reference samples to assign enterotypes to 21,510 metagenomes from 190 studies, 44 countries and six continents, excluding samples with explicit nonadult age evidence.

Signatures were identified using the original assignments of the 3,169 retained discovery samples. Genome-level relative abundances within the 1,780 reference genera were aggregated into 1,257 family-level features without renormalization. MaAsLin2 (v1.20.0) in R (v4.5.3) tested associations with enterotype as a fixed effect and cohort as a random intercept. Signatures required Benjamini–Hochberg-adjusted *q* < 0.05 and prevalence in ≥90% of samples within the enriched enterotype, yielding 114 VET1 and 290 VET2 family-level signatures (**Supplementary Table 18**).

### Characterization of viral and bacterial enterotype

Bacterial enterotypes were assigned using Enterotyper^74^ from genus-level relative abundances generated by Kraken2 against 4,824 HRGM2 representative genomes, distinguishing Bacteroides/Phocaeicola and Prevotella types. Matching bacterial and viral assignments by sample accession yielded 21,510 samples from 190 studies, 44 countries and six continents. PERMANOVA used Jensen–Shannon-type dissimilarities from full relative-abundance tables containing 70,823 viral and 1,613 bacterial genera, calculated with adonis2 in *vegan* (v2.7.3) under R (v4.4.3). R² quantified variation explained separately by country, continent or enterotype, and additional enterotype contributions after accounting for country or continent. Cross-domain analyses assessed each enterotype contribution after accounting for country and the other enterotype.

Enterotype associations with disease status, age, sex, BMI, alpha diversity and uniqueness were tested separately using binomial logistic mixed models fitted with glmer in *lme4* (v1.1-38) under R (v4.4.3), with study as a random intercept and ≥30 eligible samples per study.

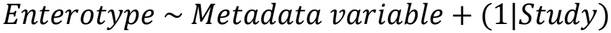

Eligible datasets contained 18,456 samples from 129 studies for disease status, 7,583 from 44 studies for age, 12,454 from 76 studies for sex, 9,835 from 52 studies for BMI and 20,755 from 145 studies for Shannon diversity, Simpson diversity and Bray–Curtis or Kendall uniqueness. Age, BMI and diversity metrics were scaled per 10 years, 5 kg/m² and one standard deviation, respectively. MetaCardis^109^ analyses included 500 samples for diet (287 from Germany and 213 from France) and 558 for antibiotic and medication use (292 from Germany and 266 from France). Binomial logistic models tested each standardized diet score (aHEI, DASH or DDS) separately, with antibiotic and medication use modeled jointly as binary variables.

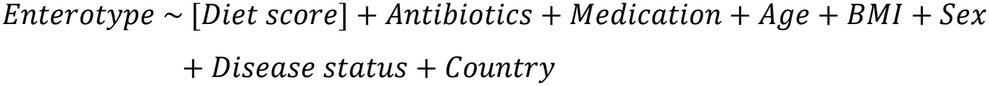

The diet-score term applied only to dietary analyses. Antibiotic exposure represented use during the preceding five years. Within-cohort disease associations were assessed in 21 cohorts containing ≥70 healthy and ≥70 disease samples, totaling 6,371 samples (2,743 healthy and 3,628 disease). Binomial logistic models relating enterotype to disease status were fitted separately for viral and bacterial enterotypes within each cohort using glm in R *stats* under R (v4.4.3).

## Data and code availability

All HRGV resources, including viral genomes, protein sequences, metadata, host metadata and the Kraken2 databases, are publicly available on Zenodo (https://doi.org/10.5281/zenodo.24434073). Analysis code, source data underlying the figures, and trained models for disease prediction and viral enterotype assignment are available at https://github.com/netbiolab/HRGV. HRGV-Profiler is available at https://github.com/netbiolab/HRGV-Profiler.

## Acknowledgements

This research was supported by the National Research Foundation of Korea (NRF), funded by the Ministry of Science and ICT (MSIT) (RS-2026-25549861, RS-2025-18362970 to I.L.).

## Author Contributions Statement

H-J.K. and I.L. conceived this study. H-J.K. constructed the catalog and performed bioinformatics analysis. W.K., J.M., J.H.C., Y.K., H.B.L., Y.J., J.K., S.L., and S.A. contributed to bioinformatic analysis. I.L. supervised the project. H-J.K. and I.L. wrote the manuscript. All authors read and approved the final manuscript.

## Competing Interests Statement

H-J.K. and I.L. are co-founders of and shareholders in DECODE BIOME Co., Ltd. The other authors declare no competing interests.

## Supplementary Figures

**Supplementary Fig. 1.**
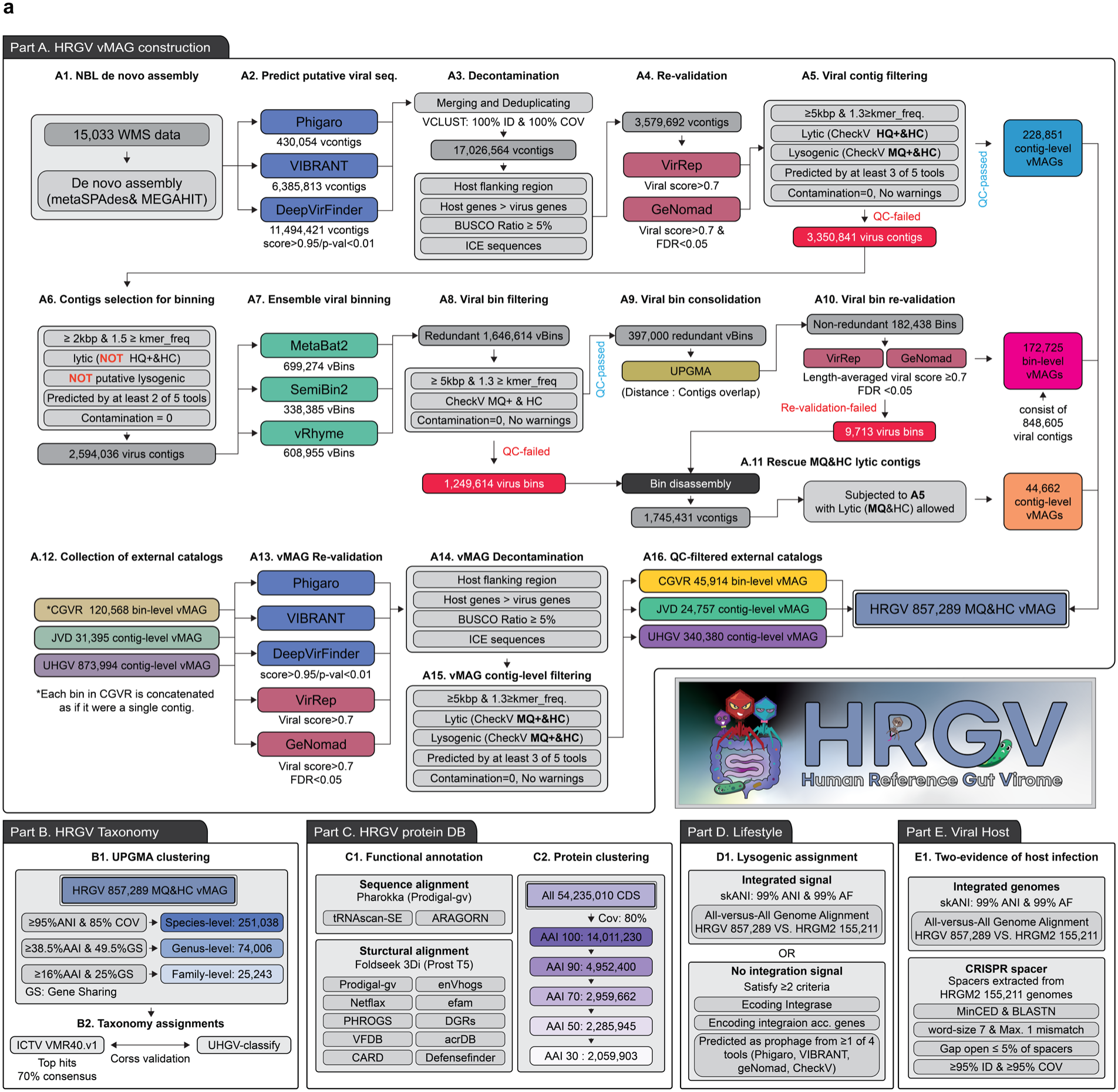
HRGV construction workflow. **a,** Overview of HRGV construction and annotation. **Part A,** Generation of 857,289 MQ+ vMAGs through de novo assembly, viral binning and reassessment of external catalogs. **Part B,** Species-, genus- and family-level clustering based on nucleotide identity, amino acid identity and gene sharing, followed by taxonomic assignment. **Part C,** Sequence- and structure-based functional annotation and hierarchical protein clustering at 100%, 90%, 70%, 50% and 30% amino acid identity. **Part D,** Viral lifestyle assignment using integration evidence, integrase and integration-accessory genes, and prophage predictions. **Part E,** Virus–host linkage based on genome integration and CRISPR spacer matches.

**Supplementary Fig. 2.**
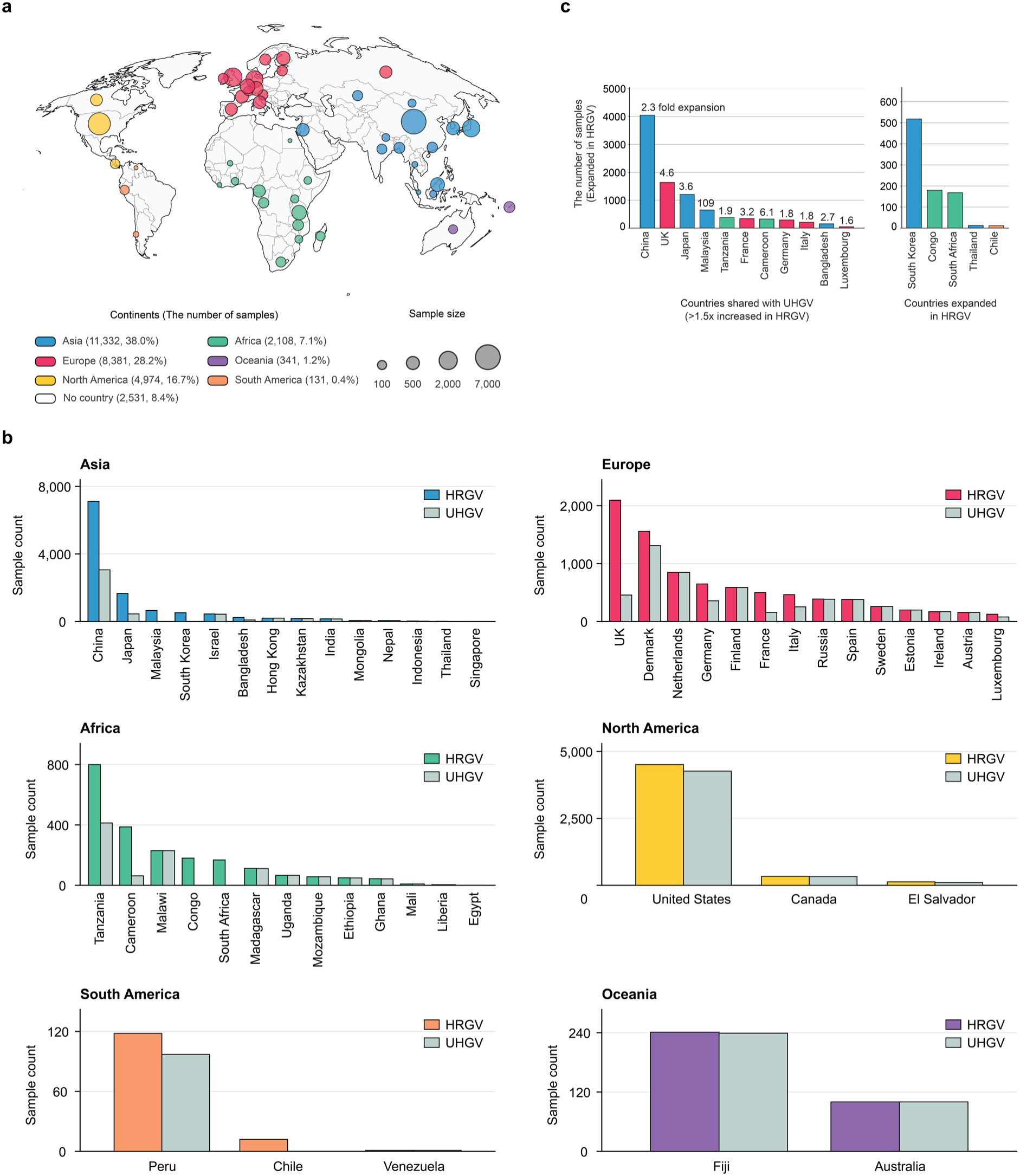
Geographic coverage of HRGV. **a,** Geographic distribution of 29,798 metagenomic samples represented in HRGV. Circle sizes indicate sample counts and colours denote continents. **b,** Country-level sample counts in HRGV and UHGV, grouped by continent. **c,** Additional samples represented in HRGV for countries with >1.5-fold representation relative to UHGV (left) and five countries absent from UHGV (right). Labels indicate HRGV-to-UHGV sample-count ratios.

**Supplementary Fig. 3.**
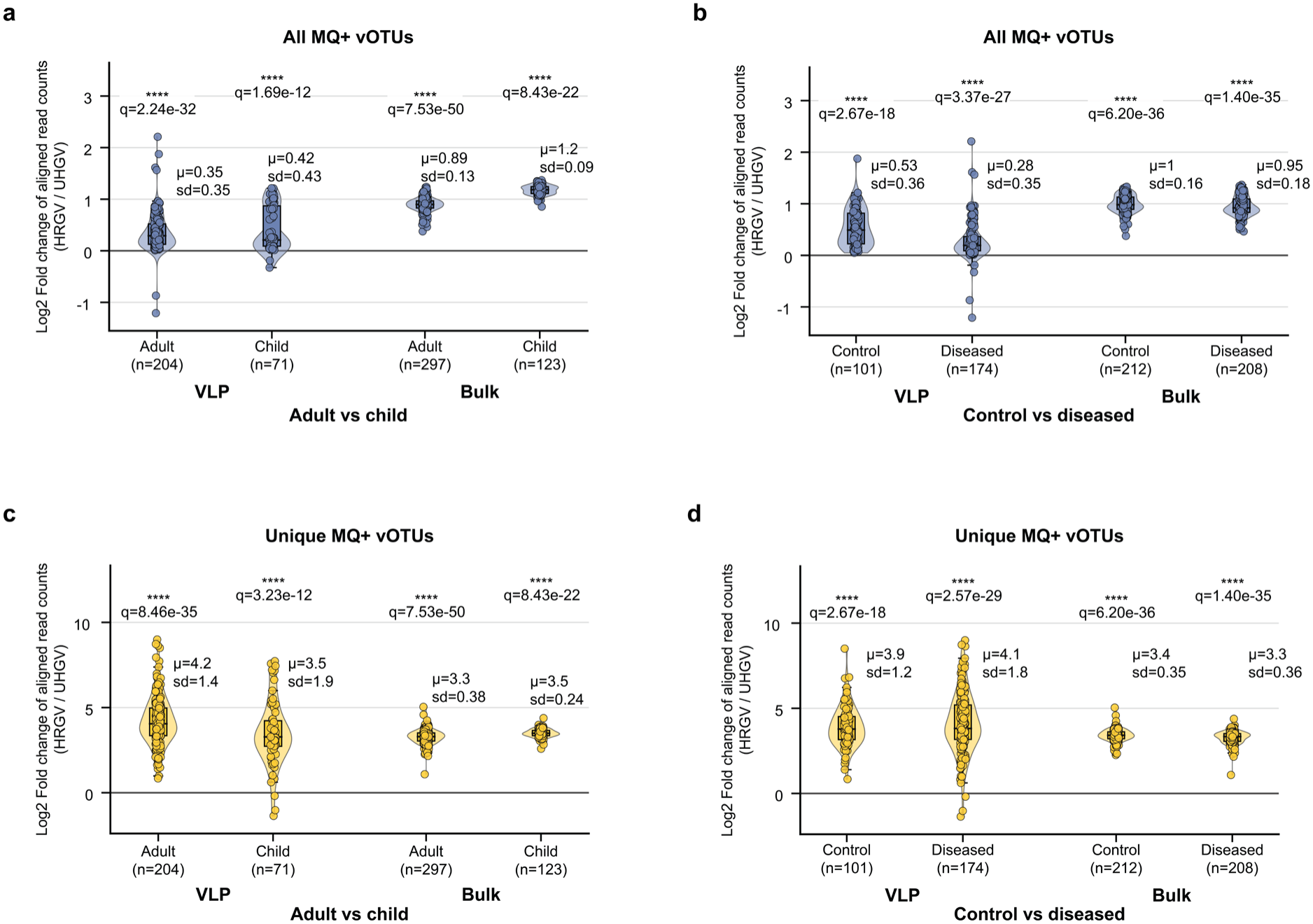
Read recruitment across age and health-status groups. **a,b** Read recruitment using all MQ+ vOTUs from HRGV and UHGV, stratified by age **(a)** and health status **(b)** within VLP and bulk datasets. **c,d,** Read recruitment using catalogue-specific MQ+ vOTUs, stratified by age **(c)** and health status **(d).** Points represent samples and show log₂ ratios of HRGV-to-UHGV aligned read counts; labels indicate means and standard deviations. Boxes show medians and IQRs; whiskers extend to observations within 1.5×IQR. (Two-sided paired Wilcoxon signed-rank tests with BH correction. **** *q* < 0.0001.)

**Supplementary Fig. 4.**
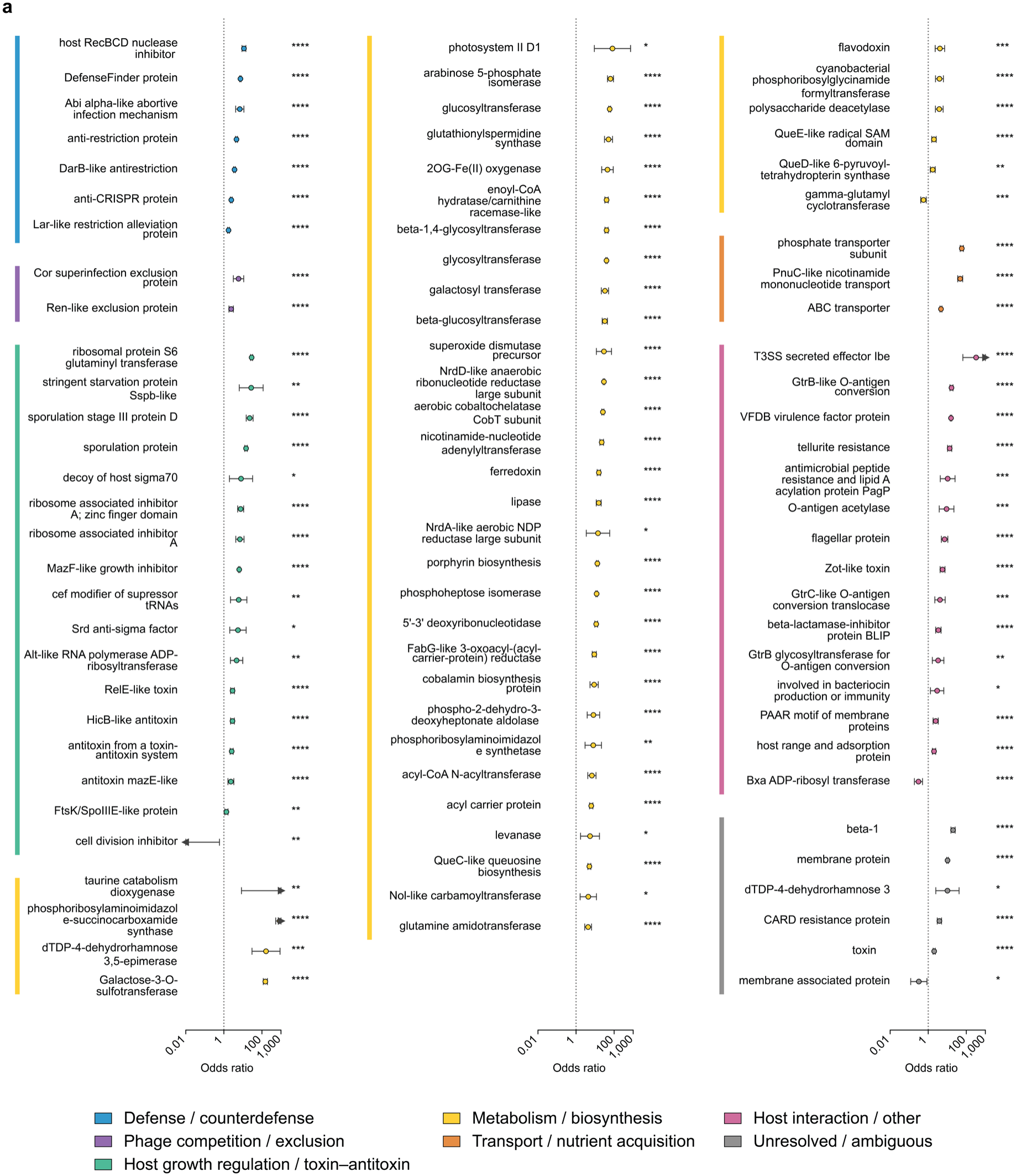
Auxiliary protein enrichment in huge phages. **a,** Auxiliary protein functions differing in prevalence between huge (≥200 kbp) and non-huge (≥10 and <200 kbp) phages across seven functional categories. Points show odds ratios on a logarithmic scale; horizontal bars indicate 95% confidence intervals. Dotted lines mark OR = 1; arrows indicate values beyond the plotted range. (Two-sided Fisher’s exact tests with BH correction across 159 products. * *q* < 0.05, ** *q* < 0.01, *** *q* < 0.001, **** *q* < 0.0001.)

**Supplementary Fig. 5.**
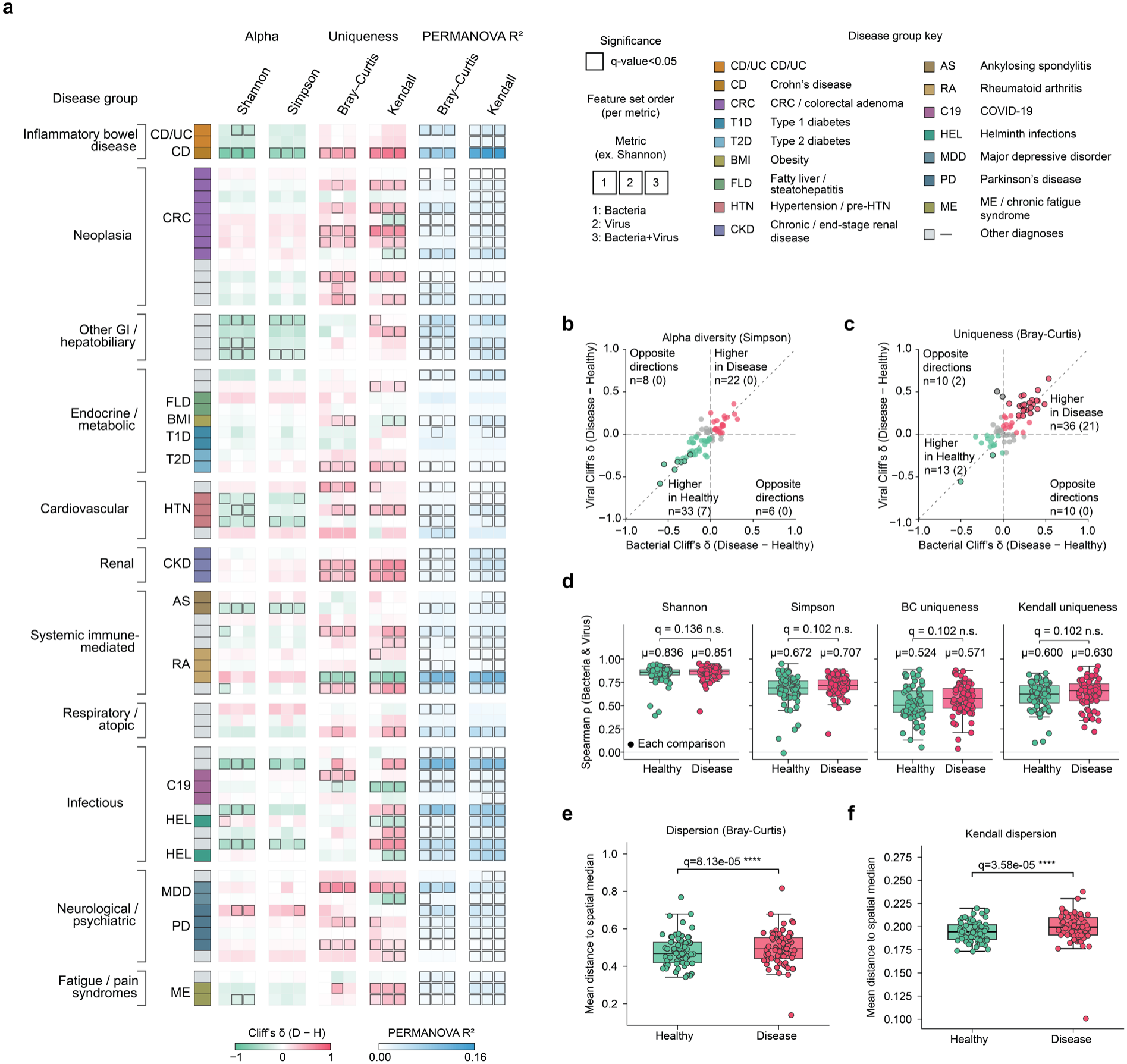
Disease-associated diversity changes in viral and bacterial communities. **a,** Diversity differences across 69 disease–healthy comparisons comprising 10,454 samples from 63 cohorts, shown for bacterial, viral and combined profiles. **b,c,** Viral and bacterial disease-associated effect sizes (Cliff’s δ) for Simpson diversity **(b)** and Bray–Curtis uniqueness **(c).** Points represent comparisons; outlined points and counts in parentheses indicate significant associations. **d,** Spearman correlations between viral and bacterial diversity metrics within healthy and disease groups. **e,f,** Viral community dispersion, measured as mean distance to the group spatial median using Bray–Curtis **(e)** or Kendall **(f)** dissimilarities. Boxes show medians and IQRs; whiskers extend to observations within 1.5×IQR. (**d–f,** two-sided paired Wilcoxon signed-rank tests with BH correction. **** *q* < 0.0001; n.s., not significant.)

**Supplementary Fig. 6.**
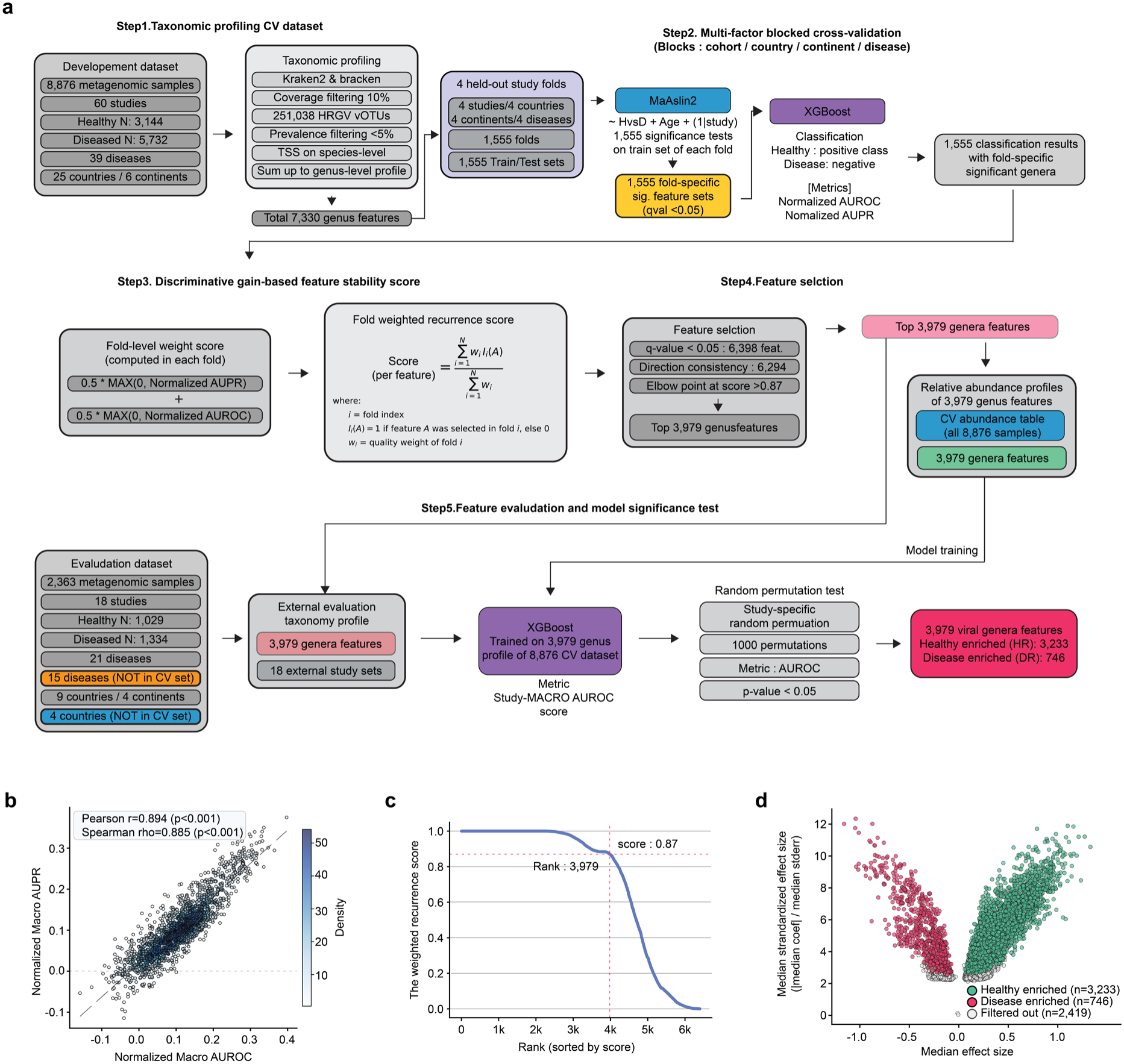
Discovery and evaluation of recurrent pan-disease viral features. **a,** Workflow using 8,876 development samples and 1,555 study-blocked cross-validation folds. Directionally consistent associations were ranked by recurrence weighted by held-out predictive performance, yielding 3,979 features at a score >0.87. External evaluation used 2,363 samples from 18 cohorts, with 1,000 label permutations per cohort. **b,** Correspondence between normalized macro AUROC and AUPR across folds; shading indicates point density. **c,** Ranked weighted recurrence scores and feature-selection threshold. **d,** Median association coefficients versus standardized magnitudes, calculated as the absolute median coefficient divided by the median standard error across significant folds.

**Supplementary Fig. 7.**
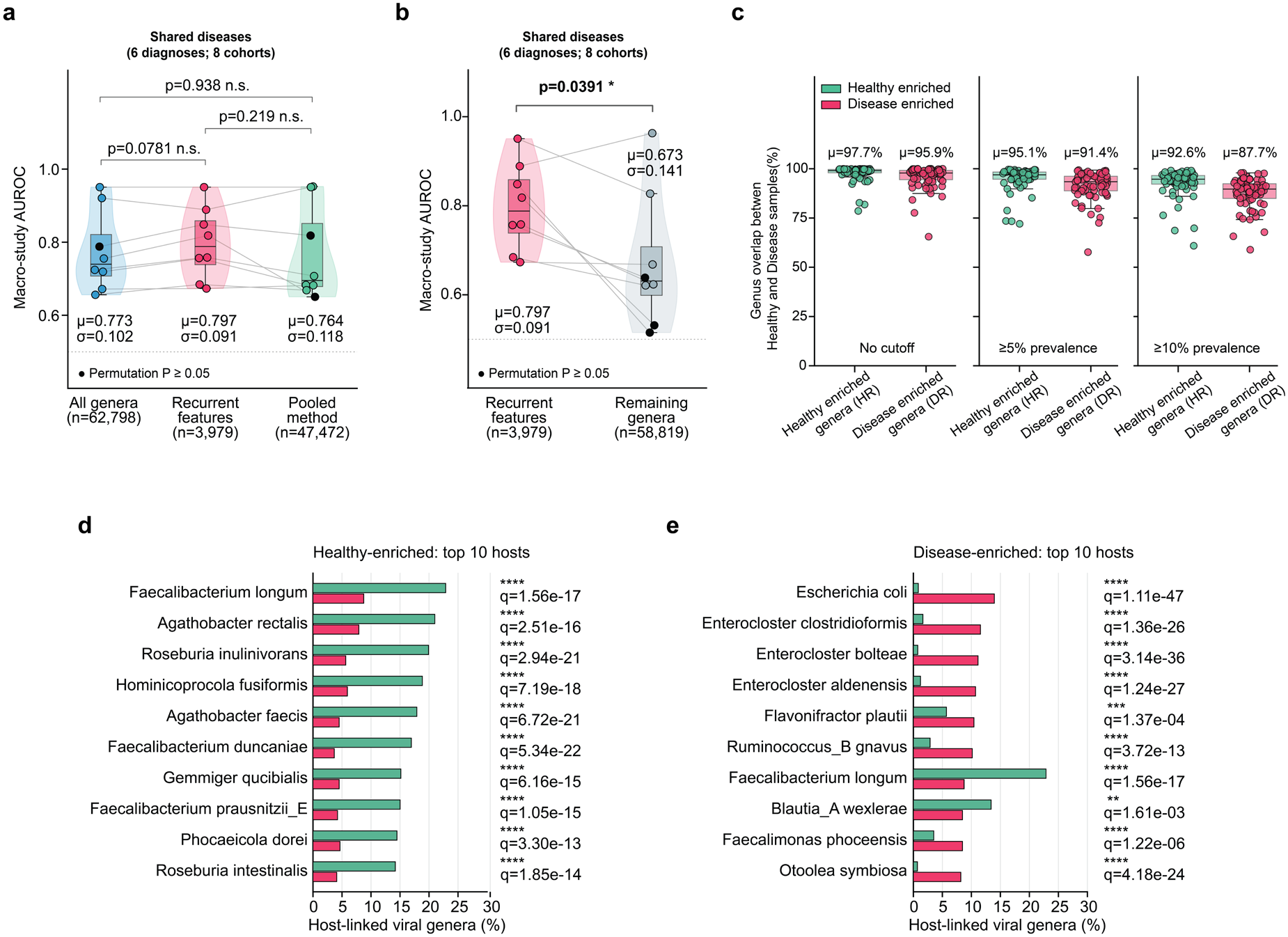
External prediction and ecological characteristics of pan-disease viral features. **a,b** Prediction across eight external cohorts containing six diseases represented in development, comparing recurrent features with all genera and pooled features **(a)** or remaining genera **(b).** Points represent cohorts. **c,** Overlap of HR and DR genera between healthy and disease groups across 69 comparisons, expressed as percentages of their union at the indicated prevalence thresholds. **d,e,** Top 10 host species ranked by numbers of linked HR **(d)** or DR **(e)** genera. Percentages are relative to 3,157 HR and 709 DR host-linked genera, respectively. Boxes show medians and IQRs; whiskers extend to observations within 1.5×IQR. (**a,b,** two-sided paired Wilcoxon signed-rank tests; **d,e,** two-sided Fisher’s exact tests with BH correction. * *P* or *q* < 0.05, ** < 0.01, *** < 0.001, **** < 0.0001; n.s., not significant.)

**Supplementary Fig. 8.**
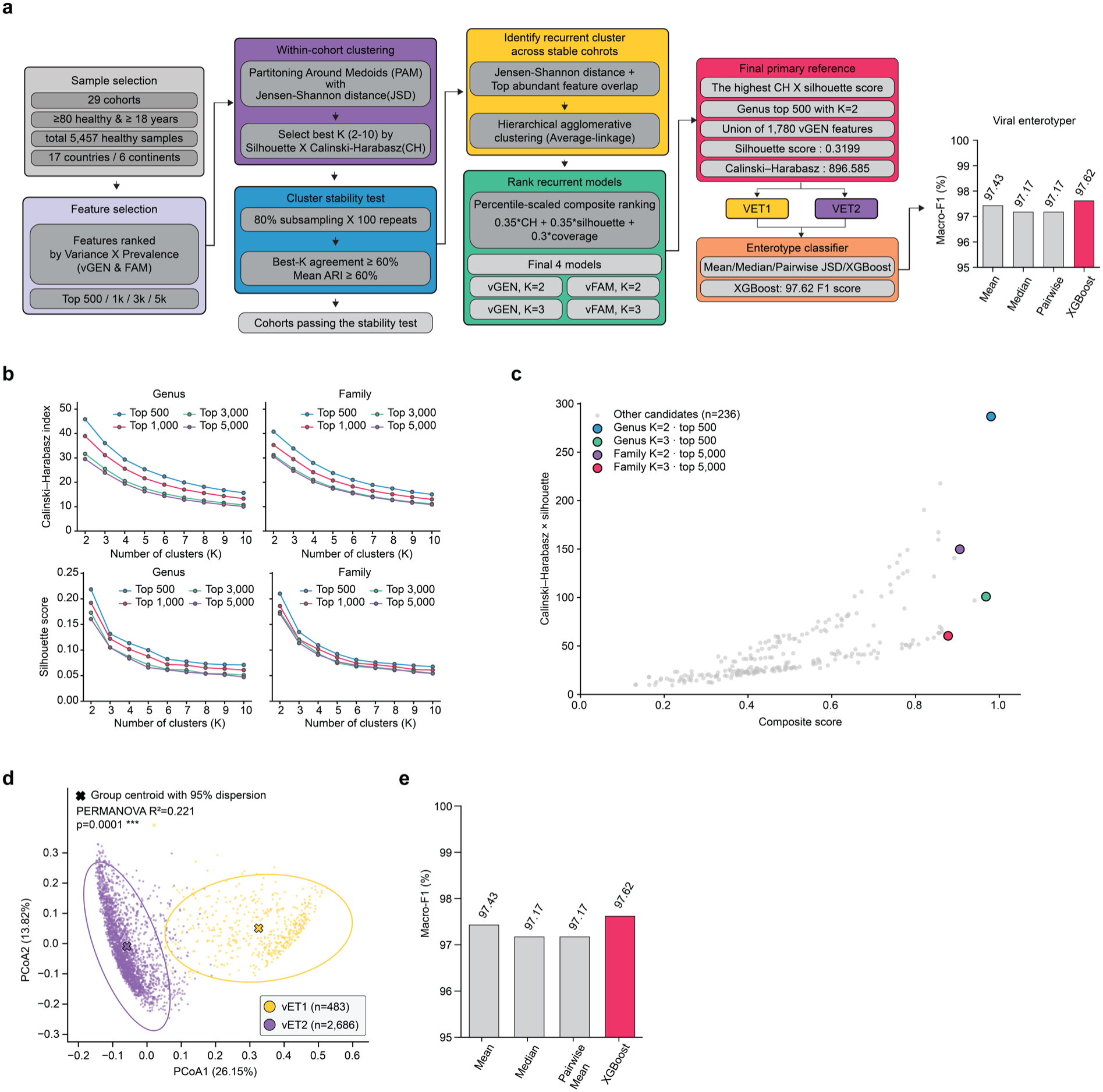
Discovery and classification of recurrent viral enterotypes. **a,** Viral enterotype discovery workflow using 5,457 healthy adult samples from 29 cohorts across 17 countries and six continents. **b,** Mean Calinski–Harabasz indices and silhouette scores across discovery cohorts for different feature counts and cluster numbers at genus and family levels. **c,** Composite ranking scores versus Calinski–Harabasz × silhouette scores for 240 candidate references, highlighting four finalists. **d,** PCoA of the selected reference comprising 483 Toyama-vET and 2,686 Alis-vET samples. Crosses indicate centroids; ellipses show 95% dispersion. **e,** Macro-F1 scores for four assignment methods, calculated from pooled out-of-fold predictions under cohort-grouped stratified tenfold cross-validation. (**d,** PERMANOVA with 9,999 permutations. *** *P* < 0.001.)

**Supplementary Fig. 9.**
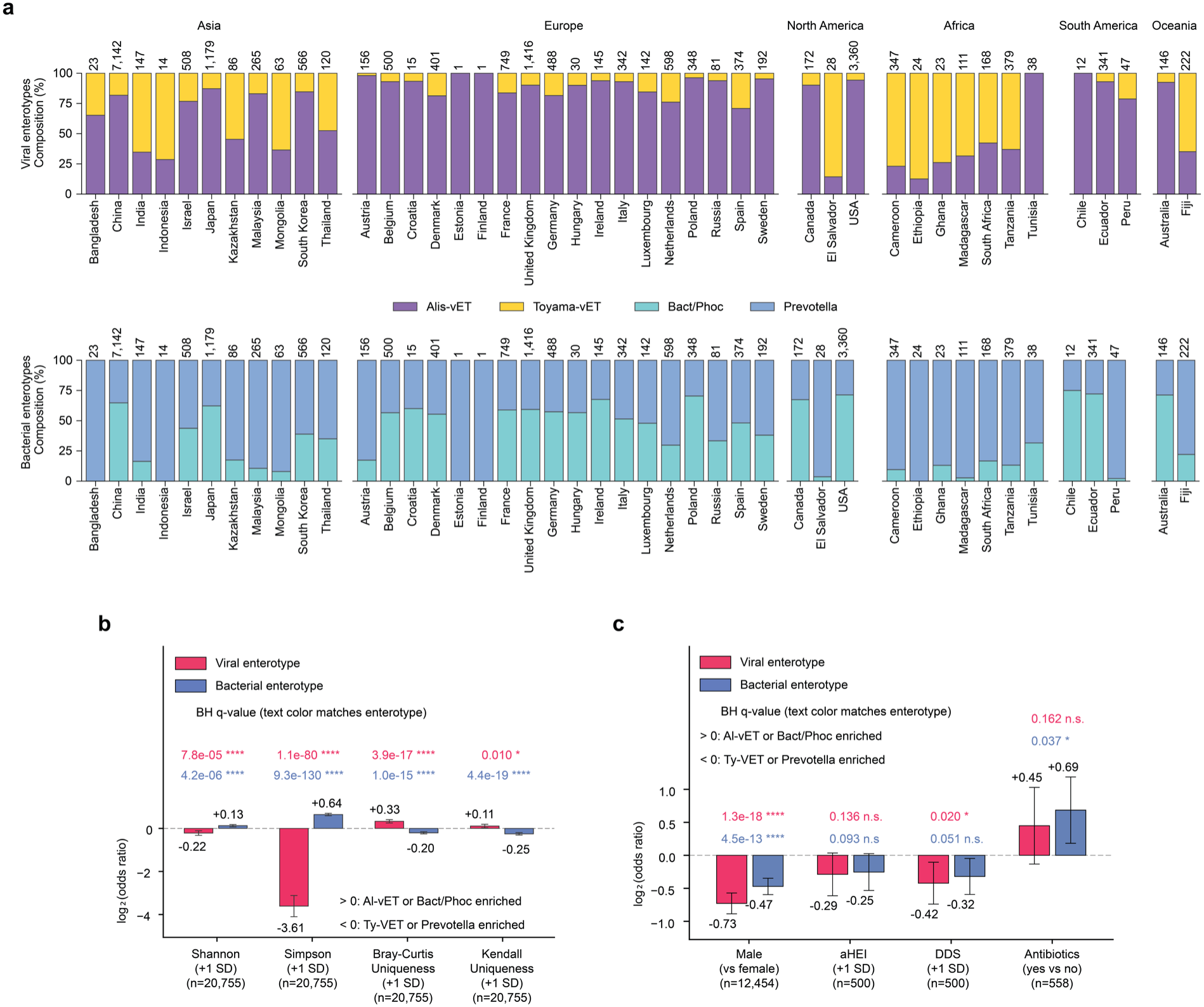
Geographic and phenotypic associations of viral and bacterial enterotypes. **a,** Viral and bacterial enterotype proportions across 21,510 matched samples from 44 countries, grouped by continent. Numbers indicate sample counts. **b,c,** Enterotype associations with diversity metrics **(b)** and sex, diet and antibiotic use **(c).** Bars show log₂ odds ratios with 95% confidence intervals. Antibiotic exposure refers to use during the preceding five years. aHEI, alternative Healthy Eating Index; DDS, dietary diversity score. (**b,c,** likelihood-ratio tests with BH correction. * *q* < 0.05, **** *q* < 0.0001; n.s., not significant.)

## Notes

### Summary of Updates

The author order has been updated, and the subject category has been revised to better reflect the scope and focus of the study. The scientific content and conclusions remain unchanged.

## References

1 Wheatley, R. M., Holtappels, D. & Koskella, B. Evaluation of bacteriophages as a signature of microbiome health: a systematic review and meta-analysis. Lancet Microbe 6, 101196 (2025). 10.1016/j.lanmic.2025.101196

2 Yan, Q. et al. The Chinese gut virus catalogue reveals gut virome diversity and disease-related viral signatures. Genome Med 17, 30 (2025). 10.1186/s13073-025-01460-6

3 Duvallet, C., Gibbons, S. M., Gurry, T., Irizarry, R. A. & Alm, E. J. Meta-analysis of gut microbiome studies identifies disease-specific and shared responses. Nat Commun 8, 1784 (2017). 10.1038/s41467-017-01973-8

4 Abbas-Egbariya, H. et al. Meta-analysis defines predominant shared microbial responses in various diseases and a specific inflammatory bowel disease signal. Genome Biol 23, 61 (2022). 10.1186/s13059-022-02637-7

5 Camargo, A. P. et al. A genomic atlas of the human gut virome elucidates genetic factors shaping host interactions. bioRxiv (2025). 10.1101/2025.11.01.686033

6 Nurk, S., Meleshko, D., Korobeynikov, A. & Pevzner, P. A. metaSPAdes: a new versatile metagenomic assembler. Genome Res 27, 824–834 (2017). 10.1101/gr.213959.116

7 Li, D., Liu, C. M., Luo, R., Sadakane, K. & Lam, T. W. MEGAHIT: an ultra-fast single-node solution for large and complex metagenomics assembly via succinct de Bruijn graph. Bioinformatics 31, 1674–1676 (2015). 10.1093/bioinformatics/btv033

8 Ren, J. et al. Identifying viruses from metagenomic data using deep learning. Quant Biol 8, 64–77 (2020). 10.1007/s40484-019-0187-4

9 Kieft, K., Zhou, Z. & Anantharaman, K. VIBRANT: automated recovery, annotation and curation of microbial viruses, and evaluation of viral community function from genomic sequences. Microbiome 8, 90 (2020). 10.1186/s40168-020-00867-0

10 Starikova, E. V. et al. Phigaro: high-throughput prophage sequence annotation. Bioinformatics 36, 3882–3884 (2020). 10.1093/bioinformatics/btaa250

11 Camargo, A. P. et al. Identification of mobile genetic elements with geNomad. Nat Biotechnol 42, 1303–1312 (2024). 10.1038/s41587-023-01953-y

12 Dong, Y., Chen, W. H. & Zhao, X. M. VirRep: a hybrid language representation learning framework for identifying viruses from human gut metagenomes. Genome Biol 25, 177 (2024). 10.1186/s13059-024-03320-9

13 Kang, D. D. et al. MetaBAT 2: an adaptive binning algorithm for robust and efficient genome reconstruction from metagenome assemblies. PeerJ 7, e7359 (2019). 10.7717/peerj.7359

14 Pan, S., Zhao, X. M. & Coelho, L. P. SemiBin2: self-supervised contrastive learning leads to better MAGs for short- and long-read sequencing. Bioinformatics 39, i21–i29 (2023). 10.1093/bioinformatics/btad209

15 Kieft, K., Adams, A., Salamzade, R., Kalan, L. & Anantharaman, K. vRhyme enables binning of viral genomes from metagenomes. Nucleic Acids Res 50, e83 (2022). 10.1093/nar/gkac341

16 Tomofuji, Y. et al. Prokaryotic and viral genomes recovered from 787 Japanese gut metagenomes revealed microbial features linked to diets, populations, and diseases. Cell Genom 2, 100219 (2022). 10.1016/j.xgen.2022.100219

17 Wang, X. et al. The genetic diversity and populational specificity of the human gut virome at single-nucleotide resolution. Microbiome 13, 188 (2025). 10.1186/s40168-025-02185-9

18 Black, E. J. et al. Virus taxonomy: the database of the International Committee on Taxonomy of Viruses. Nucleic Acids Res 54, D776–D789 (2026). 10.1093/nar/gkaf1159

19 Chen, L. et al. Animal-associated jumbo phages as widespread and active modulators of gut microbiome ecology and metabolism. Sci Adv 12, eaeb6265 (2026). 10.1126/sciadv.aeb6265

20 Nayfach, S. et al. Metagenomic compendium of 189,680 DNA viruses from the human gut microbiome. Nat Microbiol 6, 960–970 (2021). 10.1038/s41564-021-00928-6

21 Camarillo-Guerrero, L. F., Almeida, A., Rangel-Pineros, G., Finn, R. D. & Lawley, T. D. Massive expansion of human gut bacteriophage diversity. Cell 184, 1098–1109 e1099 (2021). 10.1016/j.cell.2021.01.029

22 Turner, D. et al. Abolishment of morphology-based taxa and change to binomial species names: 2022 taxonomy update of the ICTV bacterial viruses subcommittee. Arch Virol 168, 74 (2023). 10.1007/s00705-022-05694-2

23 Nishijima, S. et al. Extensive gut virome variation and its associations with host and environmental factors in a population-level cohort. Nat Commun 13, 5252 (2022). 10.1038/s41467-022-32832-w

24 Matrishin, C. B. et al. Phages are unrecognized players in the ecology of the oral pathogen Porphyromonas gingivalis. Microbiome 11, 161 (2023). 10.1186/s40168-023-01607-w

25 Bouras, G. et al. Protein structure-informed bacteriophage genome annotation with Phold. Nucleic Acids Res 54 (2026). 10.1093/nar/gkaf1448

26 Heinzinger, M. et al. Bilingual language model for protein sequence and structure. NAR Genom Bioinform 6, lqae150 (2024). 10.1093/nargab/lqae150

27 van Kempen, M. et al. Fast and accurate protein structure search with Foldseek. Nat Biotechnol 42, 243–246 (2024). 10.1038/s41587-023-01773-0

28 Bouras, G. et al. Pharokka: a fast scalable bacteriophage annotation tool. Bioinformatics 39 (2023). 10.1093/bioinformatics/btac776

29 Terzian, P. et al. PHROG: families of prokaryotic virus proteins clustered using remote homology. NAR Genom Bioinform 3, lqab067 (2021). 10.1093/nargab/lqab067

30 Chaban, Y. et al. Structural rearrangements in the phage head-to-tail interface during assembly and infection. Proc Natl Acad Sci U S A 112, 7009–7014 (2015). 10.1073/pnas.1504039112

31 Gao, Y. et al. Structures and operating principles of the replisome. Science 363 (2019). 10.1126/science.aav7003

32 Lee, S., Lewis, D. E. A. & Adhya, S. The Developmental Switch in Bacteriophage lambda: A Critical Role of the Cro Protein. J Mol Biol 430, 58–68 (2018). 10.1016/j.jmb.2017.11.005

33 Rajaure, M., Berry, J., Kongari, R., Cahill, J. & Young, R. Membrane fusion during phage lysis. Proc Natl Acad Sci U S A 112, 5497–5502 (2015). 10.1073/pnas.1420588112

34 Thompson, L. R. et al. Phage auxiliary metabolic genes and the redirection of cyanobacterial host carbon metabolism. Proc Natl Acad Sci U S A 108, E757–764 (2011). 10.1073/pnas.1102164108

35 Al-Shayeb, B. et al. Clades of huge phages from across Earth’s ecosystems. Nature 578, 425–431 (2020). 10.1038/s41586-020-2007-4

36 Li, C. et al. Gastrointestinal jumbo phages possess independent synthesis and utilization systems of NAD+. Microbiome 12, 268 (2024). 10.1186/s40168-024-01984-w

37 Haeusser, D. P. et al. The Kil peptide of bacteriophage lambda blocks Escherichia coli cytokinesis via ZipA-dependent inhibition of FtsZ assembly. PLoS Genet 10, e1004217 (2014). 10.1371/journal.pgen.1004217

38 Zamora-Caballero, S. et al. Antagonistic interactions between phage and host factors control arbitrium lysis-lysogeny decision. Nat Microbiol 9, 161–172 (2024). 10.1038/s41564-023-01550-4

39 Bondy-Denomy, J., Pawluk, A., Maxwell, K. L. & Davidson, A. R. Bacteriophage genes that inactivate the CRISPR/Cas bacterial immune system. Nature 493, 429–432 (2013). 10.1038/nature11723

40 Leavitt, J. C. et al. Bacteriophage P22 SieA-mediated superinfection exclusion. mBio 15, e0216923 (2024). 10.1128/mbio.02169-23

41 Koonin, E. V. & Krupovic, M. Why did some viruses evolve to be giants while others did not? Proc Natl Acad Sci U S A 123, e2610442123 (2026). 10.1073/pnas.2610442123

42 Ma, J. et al. A human gut metagenome-assembled genome catalogue spanning 41 countries supports genome-scale metabolic models. Nat Microbiol 11, 317–334 (2026). 10.1038/s41564-025-02206-1

43 Burstein, D. et al. Major bacterial lineages are essentially devoid of CRISPR-Cas viral defence systems. Nat Commun 7, 10613 (2016). 10.1038/ncomms10613

44 Hooton, S. et al. Campylobacter bacteriophage DA10: an excised temperate bacteriophage targeted by CRISPR-cas. BMC Genomics 21, 400 (2020). 10.1186/s12864-020-06808-3

45 Lin, X. et al. The genomic landscape of reference genomes of cultivated human gut bacteria. Nat Commun 14, 1663 (2023). 10.1038/s41467-023-37396-x

46 Bignaud, A. et al. Phages with a broad host range are common across ecosystems. Nat Microbiol 10, 2537–2549 (2025). 10.1038/s41564-025-02108-2

47 Wirbel, J. et al. Long-read metagenomics reveals phage dynamics in the human gut microbiome. Nature 649, 982–990 (2026). 10.1038/s41586-025-09786-2

48 Azam, A. H. et al. Evasion of antiviral bacterial immunity by phage tRNAs. Nat Commun 15, 9586 (2024). 10.1038/s41467-024-53789-y

49 de Jonge, P. A. et al. Gut virome profiling identifies a widespread bacteriophage family associated with metabolic syndrome. Nat Commun 13, 3594 (2022). 10.1038/s41467-022-31390-5

50 Ghosh, T. S., Shanahan, F. & O’Toole, P. W. Toward an improved definition of a healthy microbiome for healthy aging. Nat Aging 2, 1054–1069 (2022). 10.1038/s43587-022-00306-9

51 Sun, W. et al. A population-scale analysis of 36 gut microbiome studies reveals universal species signatures for common diseases. NPJ Biofilms Microbiomes 10, 96 (2024). 10.1038/s41522-024-00567-9

52 Kim, H. J. et al. A genomic catalog of the mouse gut virome reveals features associated with ageing. Nat Commun 17 (2026). 10.1038/s41467-026-75836-6

53 Zaneveld, J. R., McMinds, R. & Vega Thurber, R. Stress and stability: applying the Anna Karenina principle to animal microbiomes. Nat Microbiol 2, 17121 (2017). 10.1038/nmicrobiol.2017.121

54 Chen, T. & Guestrin, C. in Proceedings of the 22nd ACM SIGKDD International Conference on Knowledge Discovery and Data Mining 785–794 (Association for Computing Machinery, San Francisco, California, USA, 2016).

55 Mallick, H. et al. Multivariable association discovery in population-scale meta-omics studies. PLoS Comput Biol 17, e1009442 (2021). 10.1371/journal.pcbi.1009442

56 Roberts, D. R. et al. Cross-validation strategies for data with temporal, spatial, hierarchical, or phylogenetic structure. Ecography 40, 913–929 (2017). 10.1111/ecog.02881

57 Li, X. et al. Therapeutic effect of Faecalibacterium longum CM04-06 on DSS-induced ulcerative colitis in mice. J Appl Microbiol 136 (2025). 10.1093/jambio/lxaf119

58 Lv, X. et al. Gut commensal Agathobacter rectalis alleviates microglia-mediated neuroinflammation against pathogenesis of Alzheimer disease. iScience 27, 111116 (2024). 10.1016/j.isci.2024.111116

59 Martinez-Tellez, B. et al. Roseburia inulinivorans increases muscle strength. Gut 75, 2130– 2142 (2026). 10.1136/gutjnl-2025-336980

60 Arthur, J. C. et al. Intestinal inflammation targets cancer-inducing activity of the microbiota. Science 338, 120–123 (2012). 10.1126/science.1224820

61 Sarasoja, M. et al. Epidemiology, aetiology and clinical characteristics of clostridial bacteraemia: a 6-year population-based observational study of 386 patients. Eur J Clin Microbiol Infect Dis 41, 1305–1314 (2022). 10.1007/s10096-022-04491-8

62 Zhang, X. et al. Metaproteomics reveals associations between microbiome and intestinal extracellular vesicle proteins in pediatric inflammatory bowel disease. Nat Commun 9, 2873 (2018). 10.1038/s41467-018-05357-4

63 Yan, Y. et al. Commensal bacteria promote azathioprine therapy failure in inflammatory bowel disease via decreasing 6-mercaptopurine bioavailability. Cell Rep Med 4, 101153 (2023). 10.1016/j.xcrm.2023.101153

64 Sant, D. G., Woods, L. C., Barr, J. J. & McDonald, M. J. Host diversity slows bacteriophage adaptation by selecting generalists over specialists. Nat Ecol Evol 5, 350–359 (2021). 10.1038/s41559-020-01364-1

65 Lopez, J. A. et al. Abundance measurements reveal the balance between lysis and lysogeny in the human gut microbiome. Curr Biol 35, 2282–2294 e2211 (2025). 10.1016/j.cub.2025.03.073

66 Arumugam, M. et al. Enterotypes of the human gut microbiome. Nature 473, 174–180 (2011). 10.1038/nature09944

67 Zhu, X. et al. A specific enterotype derived from gut microbiome of older individuals enables favorable responses to immune checkpoint blockade therapy. Cell Host Microbe 32, 489–505 e485 (2024). 10.1016/j.chom.2024.03.002

68 Eriksen, C. et al. Gut microbiota composition outperforms chronological age in predicting systemic inflammation and incident disease risk. Nat Commun 17 (2026). 10.1038/s41467-026-77499-9

69 Wu, G. D. et al. Linking long-term dietary patterns with gut microbial enterotypes. Science 334, 105–108 (2011). 10.1126/science.1208344

70 Koren, O. et al. A guide to enterotypes across the human body: meta-analysis of microbial community structures in human microbiome datasets. PLoS Comput Biol 9, e1002863 (2013). 10.1371/journal.pcbi.1002863

71 Song, L., Zhang, L. & Fang, X. Characterizing Enterotypes in Human Metagenomics: A Viral Perspective. Front Microbiol 12, 740990 (2021). 10.3389/fmicb.2021.740990

72 Jansen, D. et al. Community Types of the Human Gut Virome are Associated with Endoscopic Outcome in Ulcerative Colitis. J Crohns Colitis 17, 1504–1513 (2023). 10.1093/ecco-jcc/jjad061

73 Wen, W. et al. Gut DNA virome enterotype dictates inflammation heterogeneity through tuning the phage-bacteria-sphingosine-intestine axis in Crohn’s disease. Cell Host Microbe 34, 460–478 e469 (2026). 10.1016/j.chom.2026.01.016

74 Keller, M. I. et al. Refined enterotyping reveals dysbiosis in global fecal metagenomes. Microbiome 14, 2024.2008.2013.607711 (2026). 10.1186/s40168-026-02531-5

75 Kong, C., Liu, G., Kalady, M. F., Jin, T. & Ma, Y. Dysbiosis of the stool DNA and RNA virome in Crohn’s disease. J Med Virol 95, e28573 (2023). 10.1002/jmv.28573

76 Fan, G. et al. Alterations in the gut virome are associated with type 2 diabetes and diabetic nephropathy. Gut Microbes 15, 2226925 (2023). 10.1080/19490976.2023.2226925

77 Walker, M. W. G. et al. Temperate phages enhance host fitness via RNA-guided flagellar remodeling. bioRxiv (2025). 10.1101/2025.07.22.666180

78 Frazao, N., Sousa, A., Lassig, M. & Gordo, I. Horizontal gene transfer overrides mutation in Escherichia coli colonizing the mammalian gut. Proc Natl Acad Sci U S A 116, 17906– 17915 (2019). 10.1073/pnas.1906958116

79 Louca, P. et al. Population-level characterisation of the human gut phageome and its association with microbial metabolites. Nat Commun 17 (2026). 10.1038/s41467-026-79230-0

80 Beier, S., Bolger, A. M., Bolger, M. E., Schwacke, R. & Usadel, B. Trimmomatic: a decade of feature-rich, high-performance NGS read preprocessing. Bioinformatics 42 (2026). 10.1093/bioinformatics/btag331

81 Langmead, B. & Salzberg, S. L. Fast gapped-read alignment with Bowtie 2. Nat Methods 9, 357–359 (2012). 10.1038/nmeth.1923

82 Zielezinski, A. et al. Ultrafast and accurate sequence alignment and clustering of viral genomes. Nat Methods 22, 1191–1194 (2025). 10.1038/s41592-025-02701-7

83 Nayfach, S. et al. CheckV assesses the quality and completeness of metagenome-assembled viral genomes. Nat Biotechnol 39, 578–585 (2021). 10.1038/s41587-020-00774-7

84 Simao, F. A., Waterhouse, R. M., Ioannidis, P., Kriventseva, E. V. & Zdobnov, E. M. BUSCO: assessing genome assembly and annotation completeness with single-copy orthologs. Bioinformatics 31, 3210–3212 (2015). 10.1093/bioinformatics/btv351

85 Shaw, J. & Yu, Y. W. Fast and robust metagenomic sequence comparison through sparse chaining with skani. Nat Methods 20, 1661–1665 (2023). 10.1038/s41592-023-02018-3

86 Buchfink, B., Reuter, K. & Drost, H. G. Sensitive protein alignments at tree-of-life scale using DIAMOND. Nat Methods 18, 366–368 (2021). 10.1038/s41592-021-01101-x

87 Camacho, C. et al. BLAST+: architecture and applications. BMC Bioinformatics 10, 421 (2009). 10.1186/1471-2105-10-421

88 Tettelin, H. et al. Genome analysis of multiple pathogenic isolates of Streptococcus agalactiae: implications for the microbial “pan-genome”. Proc Natl Acad Sci U S A 102, 13950–13955 (2005). 10.1073/pnas.0506758102

89 Virtanen, P. et al. SciPy 1.0: fundamental algorithms for scientific computing in Python. Nat Methods 17, 261–272 (2020). 10.1038/s41592-019-0686-2

90 Li, H. Minimap2: pairwise alignment for nucleotide sequences. Bioinformatics 34, 3094– 3100 (2018). 10.1093/bioinformatics/bty191

91 Steinegger, M. & Soding, J. MMseqs2 enables sensitive protein sequence searching for the analysis of massive data sets. Nat Biotechnol 35, 1026–1028 (2017). 10.1038/nbt.3988

92 Katoh, K. & Standley, D. M. MAFFT multiple sequence alignment software version 7: improvements in performance and usability. Mol Biol Evol 30, 772–780 (2013). 10.1093/molbev/mst010

93 Steenwyk, J. L., Buida, T. J., 3rd, Li, Y., Shen, X. X. & Rokas, A. ClipKIT: A multiple sequence alignment trimming software for accurate phylogenomic inference. PLoS Biol 18, e3001007 (2020). 10.1371/journal.pbio.3001007

94 Price, M. N., Dehal, P. S. & Arkin, A. P. FastTree 2--approximately maximum-likelihood trees for large alignments. PLoS One 5, e9490 (2010). 10.1371/journal.pone.0009490

95 Huerta-Cepas, J., Dopazo, J. & Gabaldon, T. ETE: a python Environment for Tree Exploration. BMC Bioinformatics 11, 24 (2010). 10.1186/1471-2105-11-24

96 Letunic, I. & Bork, P. Interactive Tree of Life (iTOL) v6: recent updates to the phylogenetic tree display and annotation tool. Nucleic Acids Res 52, W78–W82 (2024). 10.1093/nar/gkae268

97 Alcock, B. P. et al. CARD 2023: expanded curation, support for machine learning, and resistome prediction at the Comprehensive Antibiotic Resistance Database. Nucleic Acids Res 51, D690–D699 (2023). 10.1093/nar/gkac920

98 Liu, B., Zheng, D., Zhou, S., Chen, L. & Yang, J. VFDB 2022: a general classification scheme for bacterial virulence factors. Nucleic Acids Res 50, D912–D917 (2022). 10.1093/nar/gkab1107

99 Laslett, D. & Canback, B. ARAGORN, a program to detect tRNA genes and tmRNA genes in nucleotide sequences. Nucleic Acids Res 32, 11–16 (2004). 10.1093/nar/gkh152

100 Chan, P. P., Lin, B. Y., Mak, A. J. & Lowe, T. M. tRNAscan-SE 2.0: improved detection and functional classification of transfer RNA genes. Nucleic Acids Res 49, 9077–9096 (2021). 10.1093/nar/gkab688

101 Bland, C. et al. CRISPR recognition tool (CRT): a tool for automatic detection of clustered regularly interspaced palindromic repeats. BMC Bioinformatics 8, 209 (2007). 10.1186/1471-2105-8-209

102 Tesson, F. et al. Systematic and quantitative view of the antiviral arsenal of prokaryotes. Nat Commun 13, 2561 (2022). 10.1038/s41467-022-30269-9

103 Huang, L. et al. AcrDB: a database of anti-CRISPR operons in prokaryotes and viruses. Nucleic Acids Res 49, D622–D629 (2021). 10.1093/nar/gkaa857

104 Saha, C. K. & Atkinson, G. C. NetFlax: identification of a core combinatorial network of proteinaceous toxin-antitoxin systems in microbes.

105 Wood, D. E., Lu, J. & Langmead, B. Improved metagenomic analysis with Kraken 2. Genome Biol 20, 257 (2019). 10.1186/s13059-019-1891-0

106 Lu, J., Breitwieser, F. P., Thielen, P. & Salzberg, S. L. Bracken: estimating species abundance in metagenomics data. PeerJ Comput Sci 3 (2017). 10.7717/peerj-cs.104

107 Pinto, Y., Chakraborty, M., Jain, N. & Bhatt, A. S. Phage-inclusive profiling of human gut microbiomes with Phanta. Nat Biotechnol 42, 651–662 (2024). 10.1038/s41587-023-01799-4

108 Hagberg, A. A., Schult, D. A. & Swart, P. J. in Proceedings of the 7th Python in Science Conference (SciPy2008). (eds Gaël Varoquaux, Travis Vaught, & Jarrod Millman) 11–15.

109 Fromentin, S. et al. Microbiome and metabolome features of the cardiometabolic disease spectrum. Nat Med 28, 303–314 (2022). 10.1038/s41591-022-01688-4

